# Detecting constraints on mammalian gene order with a neutral model of genome evolution

**DOI:** 10.64898/2026.12.08.772239

**Authors:** Alexander S. Moffett, Michele Di Pierro

## Abstract

We present a method, called SASQUATCH, which detects potential evolutionary constraints on gene order from comparative analyses of genomes. SASQUATCH relies on an analytical neutral model of gene order evolution, the branch-dependent correlated breakage model (CBM), which we develop here, fit to microsynteny block size distributions. SASQUATCH then detects deviations from the expected behavior under the neutral CBM to identify evolutionary constraints on gene order. Among microsynteny blocks between human and possum, we identify candidate blocks of genes that may be under evolutionary constraint throughout all therian mammals. As compared with unconstrained gene blocks, constrained gene blocks have shorter inter-gene distances, a higher degree of gene conservation, and a higher degree of gene co-expression. Our results are consistent with previous reports that gene order evolution in mammals is mostly neutral, while predicting regions of the ancestral mammalian genome that may be under purifying selection for their gene order. The branch-dependent CBM and SASQUATCH provide powerful tools to study many other aspects of genome evolution and gene-order based phylogenetics.

## 1 Introduction

What role does selection play in shaping gene order in the genomes of eukaryotic organisms? This long-standing question asks both how prevalent selection on gene order is, usually measured by the fraction of genes in an ancestral genome under selection for their order, and which specific sets of genes are under such selective constraint. Comparative analyses have revealed striking conservation of gene order, also called microsynteny, across hundreds of millions of years of evolution in yeast [1, 2, 3], insects [4], and mammals [5, 6, 2, 7, 8]. However, it is not immediately obvious to what degree microsynteny can be explained by shared ancestry and purely neutral processes proceeding at a sufficiently slow rate. On even longer inter-phylum timescales, strict conservation of gene order is largely, but not completely, lost [9, 10], further bringing the role of widespread selection on gene order into question.

From a coarse-grained perspective, the relatively constant decay of microsynteny with evolutionary distance has been cited as evidence that eukaryotic gene order evolution is largely neutral [4, 3]. For specific genomic regions, one approach to differentiate between microsynteny due to neutral processes and due to selection is to determine if a set of genes is more conserved than expected under a neutral model of gene order evolution. This approach has been used to find specific sets of genes [5, 6, 11], leading to the conclusion that a relatively small fraction of genes are under selection for their order. Sets of genes under selection for their order are associated with co-expression and shared cis-regulatory elements, suggesting that functionally important co-regulation may be responsible for selective constraints on gene order [1, 5, 12, 13, 14, 15].

Despite many successes, previous methods used to detect selection on gene order do not make full use of phylogenetic evidence available from comparative genomics analysis, namely the number of gene order loss events implied by the data. At the same time, neutral models of gene order evolution are largely variants of the random breakage model (RBM) [16], sometimes called the pseudo-random (or pseudo-uniform) breakage model when variations in breakage rates due to inter-gene distance difference are ignored [17]. However, several studies have suggested that a correlated breakage model (CBM) where pairs of nearby breakpoints form due to inversions is a more accurate neutral model [18, 17, 19]. Other methods employ comparisons of conserved gene blocks with randomly chosen gene blocks, as in the work of Ling *et al*. [20] who directly compared the total evolutionary time over which chosen gene clusters were conserved with the empirical distribution of conservation times for randomly chosen gene clusters of the same size. While this work was on bacteria, the method could be applied directly to eukaryotes. However, this method suffers from the fact that the origins of purportedly neutral gene clusters in the species tree are left undefined, so that gene clusters of interest are compared with a mixture of recently-formed and ancient neutrally-evolving gene clusters.

In previous work [19], we developed consistent statistical theories of the RBM, CBM, and the fragile breakage model (FBM) [21, 22, 23, 24, 25, 26], showing that the CBM and the FBM both describe mammalian synteny block size distributions well. Here, we adopt the CBM as a neutral model of gene order evolution and extend analytical results for the synteny block size distribution to have branch-dependent parameters. In analogy to Markov chain amino acid and nucleotide substitution models [27, 28] and extensions allowing for inference of selection through estimates of non-synonymous to synonymous substitution ratios [29, 30], we introduce SASQUATCH (**S**election **A**nalysis of **S**ynteny with high **QUA**li**T**y **CH**romosome-length assemblies), a method to detect blocks of genes that remain in microsynteny over longer evolutionary times than expected by the neutral CBM.

We apply SASQUATCH to a set of 193 mammalian, and one bird, genome assemblies, identifying blocks of genes that may be under evolutionary constraint. The genes within the constrained gene blocks are more conserved and more highly co-expressed in human cell lines than genes within other deeply conserved mammalian microsynteny blocks, suggesting that the constrained gene blocks are indeed under greater selective pressure. Overall, the branch-dependent CBM and SASQUATCH together introduce the powerful tools of model-based phylogenetics to the study of gene order evolution.

## 2 Results

The exact definition of conserved gene order varies, including microsynteny (also called co-linearity) where the strict ordering of genes is conserved with some defects allowed [31], conserved pairs of neighboring orthologs [1], and gene clusters where the composition, but not necessarily the strict ordering, of orthologs in a chromosomal region is conserved [32]. We use the terms microsynteny and synteny interchangeably throughout this article, and we use the term “gene block” to mean a sequence of neighboring genes in a specific order, whether this order is conserved across multiple species or not. We also note that in our microsynteny analysis we collapse neighboring homologous genes in each genome into representative “tandem duplication equivalence classes” (TDECs) [33], as is common practice. We measure sizes of microsynteny blocks by the number of TDECs they contain, although we refer to synteny block size as the “number of genes”.

### 2.1 The branch-dependent CBM: a neutral model of gene order evolution

One way to study large-scale genome evolution is to infer the ancestral order of genetic elements from a dataset of genome assemblies in a comparative analysis [34, 35]. In this case, one can approximately recreate the series of structural mutations that occurred and fixed in different lineages, explicitly describing the broken and newly formed connections between chromosomal regions.

Another approach is to instead focus directly on comparisons between genome assemblies in the dataset. Rather than recreating the order of genetic elements in ancestral genomes, one can view the set of synteny blocks between any two genomes in the dataset as the result of accumulated disruptions, called evolutionary breakpoints, in the order of genetic elements along each lineage leading from ancestor to sequenced genome. The exact effects of structural mutations are ignored. For example, suppose an inversion occurs within a chromosome. Two evolutionary breakpoints have formed and we have three new synteny blocks when comparing the resulting genome with another on a lineage not affected by the inversion (Fig. 1a). We ignore the fact that part of one ancestral chromosome is now attached to another, instead focusing on the evolutionary dynamics of synteny blocks. The collection of evolutionary breakpoints that form on both lineages from ancestor to sequenced genome then determine the set of synteny blocks between the two sequenced genomes (Fig. 1a).

**Figure 1:**
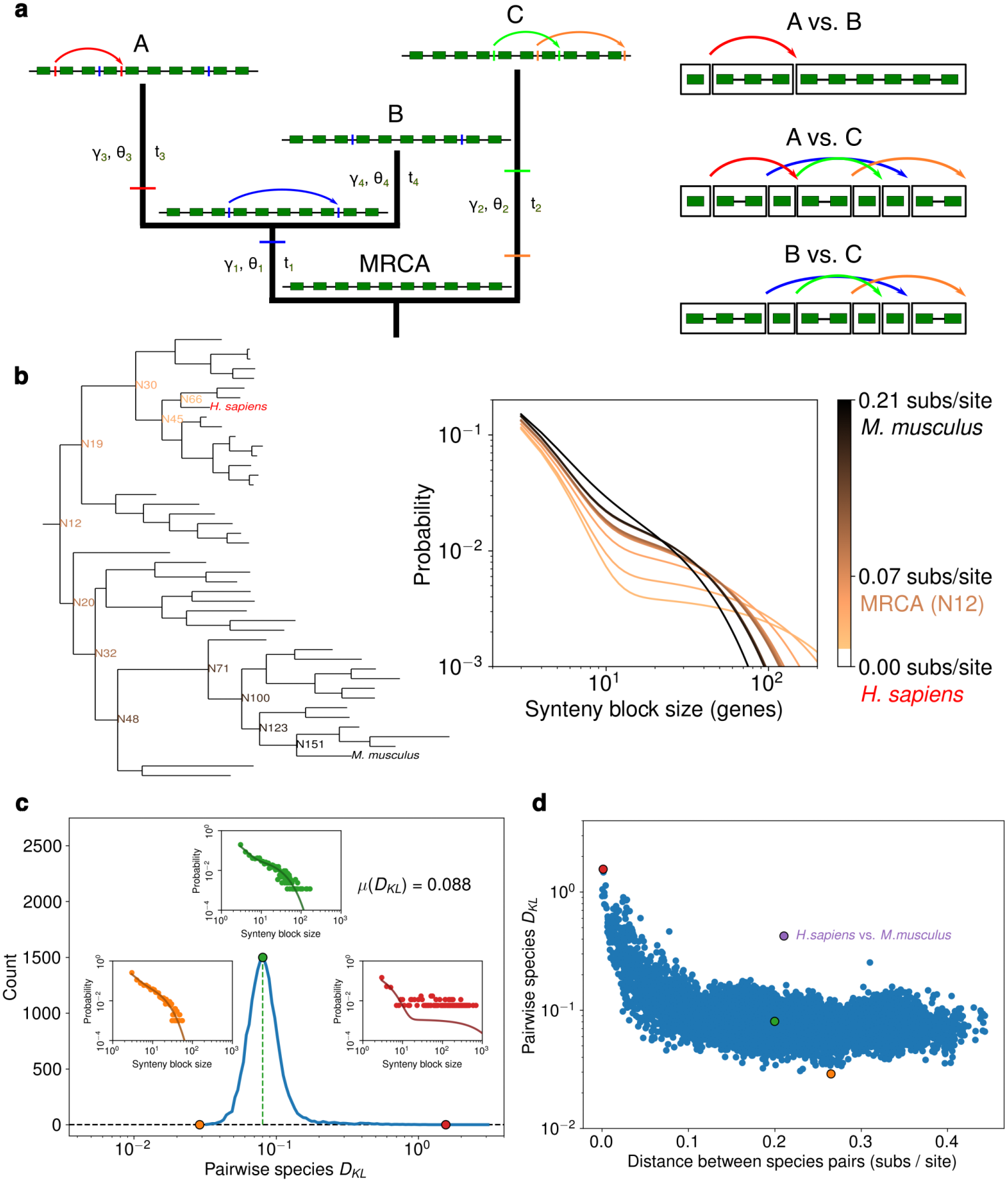
The branch-dependent correlated breakage model (CBM). **a** A realization of the branch-dependent CBM. The three extant genomes A, B, and C are shown related by a phylogenetic tree, with the most recent common ancestor (MRCA) shown. 2-cut events are shown on the tree as horizontal lines on branches, with the corresponding 2-cut shown on the node above the corresponding branch. On the right hand side, we show sizes of microsynteny blocks between genomes A, B, and C. Microsynteny blocks are determined by the 2-cuts occurring on the branches along species tree paths between each pair of genomes. **b** Theoretical synteny block sizes for comparison of the human genome with each ancestral species along the path from human to mouse. **c** The distribution of pairwise Kullback-Leibler divergences contributing to the overall objective function 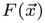, used to fit the CBM. The left-most inset plot in orange shows the distribution for the species pair with the lowest Kullback-Leibler divergence, the center inset plot in green shows the same for the median species pair, and the right-most inset plot in red shows the same for the species pair with the largest Kullback-Leibler divergence. In each inset plot, dots represent the actual synteny block size distribution, while the solid line is the theoretical distribution. **d** The neutral model fits distantly related species pairs better than than closely related species pairs. The orange, green, and red dots correspond to the best, median, and worst species pair fits shown in **c**. The human-mouse comparison, which is between two highly-curated genome assemblies and annotations is highlighted in purple.

This view allows the use of stick-breaking processes [36] to model genome evolution. The classic model of Nadeau and Taylor is a simple example of a stick-breaking process [16], where evolutionary breakpoints form randomly along chromosomes leading to an exponential distribution of synteny block sizes. Synteny block size distributions contain information about the rates and spatial organization of structural mutation which can be extracted using stick-breaking models [16, 37, 38, 39, 40, 41, 42, 43, 19]. Directly modeling distributions of synteny block sizes avoids the need to infer ancestral genetic element order, and as we show here allows for statistical testing of evolution constraints on gene order. We introduce the branch-dependent CBM (Fig. 1a-b) and derive analytical synteny block size distributions and gene block survival probabilities. The CBM is a neutral model of genome evolution allowing for paired breakpoints with a geometrically-distributed number of genes between them [19]. The CBM is agnostic to the mechanism generating correlations between breakpoints, which could be due to 3D genome structure [18, 44], inversions [17], or other underlying causes of fragile breakage regions [21, 22, 23, 24, 25, 26]. The CBM is distinguished from the FBM because the CBM does not explicitly have breakpoint “hotspots” and “coldspots” (i.e. it has translational symmetry along the genome), but in practice the two models have similar statistical properties [19].

To describe the CBM, we use the term “2-cut” to describe a pair of breakpoints that occur simultaneously. For convenience we refer to one of these breakpoints as the “initial 2-cut” and the other as the “final 2-cut”, although there is no true distinction between the two breakpoints and in no way does one occur before the other. The probability that *N* intial 2-cuts occur at an inter-gene region on branch *l* of a species tree is Poisson distributed, with parameter *γ*_l_*t*_l_. Here *γ*_l_ is the 2-cut rate, while *t*_l_ is the length of the tree branch, either measured in units of time or substitutions per site. We use subs/site here. Given an initial 2-cut, the probability that corresponding final 2-cut will occur *n* genes away is given by the geometric distribution

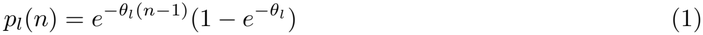

where *θ*_l_ is the 2-cut size parameter.

The distribution of synteny block sizes between species (either extant or ancestral) *A* and *B* depends on *γ*_l_ and *θ*_l_ for each branch *l* on the species tree path between *A* and *B*. We write set of branches along the shortest path between species *A* and *B* on the species tree as *P*(*A, B*). To write down the synteny block size distribution, we first define the following quantities

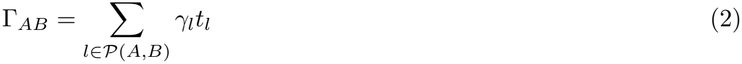

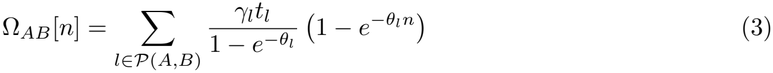

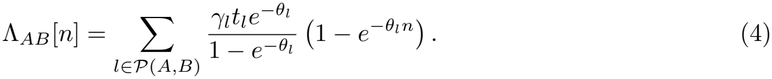

where *n* is the number of genes in a synteny block. We use a minimum synteny block size of *n*_min_ = 3, which we chose to ensure statistical significance of synteny blocks [33]. The synteny block size distribution between *A* and *B* (Fig. 1c) is

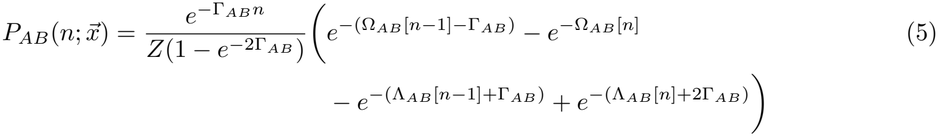

with *n* ∈ *{n*_min_, *n*_min_ + 1, *n*_min_ + 2, … }, parameter vector 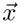, and normalization constant *Z*. See the Supplementary Information for a derivation of Eq. 5. Forward stochastic simulations of the branch-dependent CBM closely match the theoretical distribution in Eq. 5 for several randomly-chosen parameter sets (Fig. S1).

The probability of a block of *n* genes remaining together in the same order over branch *l* of the species tree is

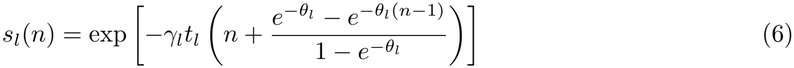

See the Supplementary Information for a derivation of Eq. 6. Forward stochastic simulations of the branch-dependent CBM closely match the theoretical probabilities in Eq. 6 for random parameters (Fig. S1). We use Eq. 6 to calculate the distribution of total conservation times, *P* (*T*), for each block of *n* genes (Eq. S53, Fig. S2, see Methods and Supplementary Information for details).

### 2.2 The branch-dependent CBM reveals reveals patterns of gene order evolution across mammalian phylogeny

We fit the branch-dependent CBM to a comparative analysis of 193 mammal genomes and a single outgroup bird genome from our previous work [33], using microsynteny size distributions and a species tree produced by OrthoFinder [46, 47, 48, 49] (see Methods for details). The branch-dependent CBM can be used to calculate microsynteny block size distributions between any two nodes on the species tree, including between internal, ancestral nodes (Fig. 1c). The neutral model was able to closely fit synteny block size distributions between most pairs of species (Fig. 1d), with the worst fits to synteny block distributions between closely related species (Fig. 1e). This is an expected limitation of our model [19], reflecting our assumptions. We also fit a branch-independent model to the data, unsurprisingly resulting in an overall worse fit than the branch-dependent model (Fig. S4). Still, the branch-independent model may be an acceptable description of genome evolution in some circumstances.

Inferred 2-cut rates *γ*_l_ are shown mapped to the species tree (Fig. 2), highlighting increased genome evolution rate in marsupials, rodents, and primates. The expected number of evolutionary breakpoints (EBs) for a single inter-gene region per unit of protein evolution (with protein evolution measured in subs/site), 2*γ*_l_, varied between the minimum allowed value of 2 *·* 10^*−*3^ sites/sub to nearly 10 sites/sub (Figs. 2 & S5). The inferred 2-cut size parameters *θ*_l_ where largely constant from branch to branch (Figs. S3 & S5), although the mean number of genes between initial and final 2-cuts varied from about 1.7 genes to 51 genes.

**Figure 2:**
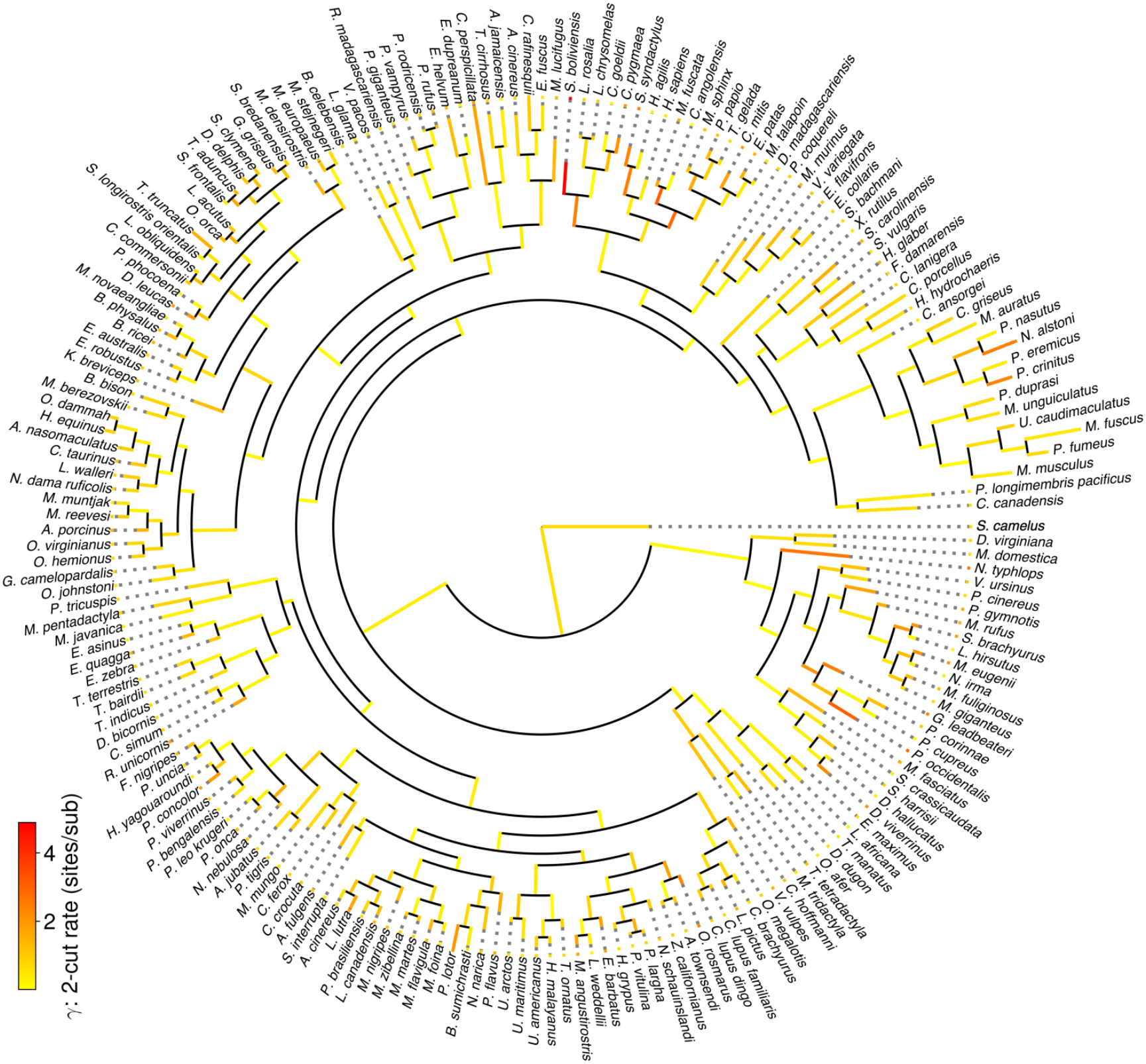
Inferred 2-cut rates (in sites/sub) for each branch of the species tree inferred for our dataset of 193 mammalian genomes and 1 outgroup bird genome. The 2-cut rate is fairly uniform across mammalian clades, with notably accelerated breakpoint rates within primates, rodents, and marsupials. See Fig. S3 for inferred θ_*l*_ values mapped onto the species tree. The tree image was created using the ETE3 toolkit [45].

### 2.3 SASQUATCH: a method for detecting evolutionary constraints on gene order

Using the parameters inferred by fitting the CBM to synteny block size distributions, we can calculate the probabilities of patterns of gene block loss throughout evolution according to the neutral model (Fig. 3). For any block of genes in any genome in the dataset we can calculate the expected evolutionary time over which the block has survived in the given order, and also calculate the probability of the gene block surviving at least as long as is likely under the neutral CBM. If this probability is very low, we infer that a gene block may be under evolutionary constraint beyond typical gene blocks in the dataset (Fig. 3). We call this method SASQUATCH. Python code for SASQUATCH is available at https://github.com/amoffett/SASQUATCH.

**Figure 3:**
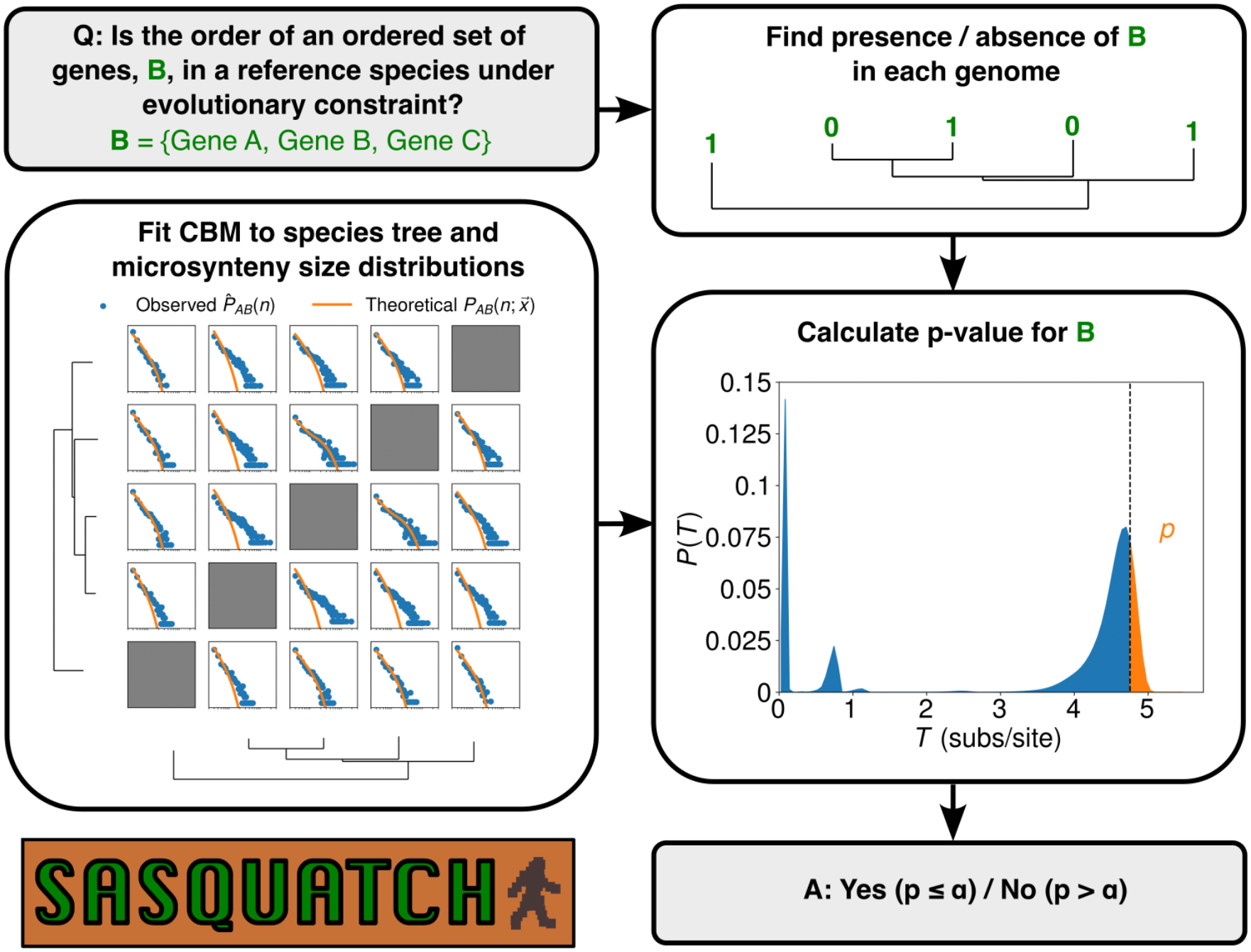
An overview of SASQUATCH. SASQUATCH takes gene blocks as input and determines whether the evolutionary history of each block is likely to have occurred under the neutral correlated breakage model (CBM). SASQUATCH uses the distributions of microsynteny block sizes between all pairs of genomes in a dataset, in addition to a species tree with branch lengths, to infer branch-dependent parameters for the CBM. Once these parameters are inferred, SASQUATCH can take any gene block as input, determine whether it is present or absent in each genome, and use the CBM parameters to calculate the probability that the gene block is more conserved than would be expected by the CBM. These gene blocks are likely under evolutionary constraint. All tree images in this figure were created using Biopython [50].

Given an input gene block with *n* genes (i.e. TDECs), we determine if homologs of those genes are present in the given order in each genome. Encoding presence in a genome as 1 and absence as 0, we determine the most recent common ancestor (MRCA) in the species tree of all genomes with the gene block present and re-root the species tree at this MRCA. We can conclude that the gene block of interest was present in the MRCA genome and proceed to model the evolutionary dynamics of the gene block moving up the species tree using a branch-dependent Markov process with transition probability matrix

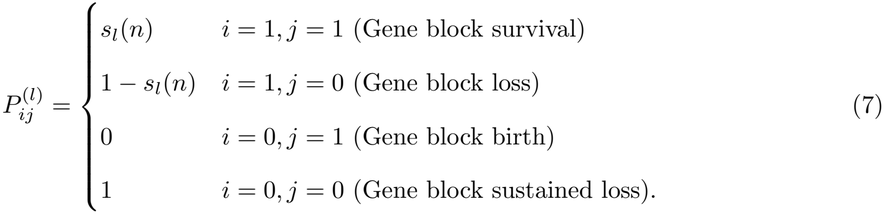

This allows us to calculate the overall probability of a gene block present in the MRCA genome surviving a given amount of evolutionary time, *T* , either conditioned on presence and absence in sequenced genomes or without conditioning, *P* (*T*) (Eq. S53). If a gene block has been conserved for amount of evolutionary time that is much greater than is likely under the neutral CBM, we conclude that the gene block is likely under some evolutionary constraint. See the Methods section and Supplementary Information for details.

Unlike synonymous nucleotide substitutions in protein-coding gene evolution, there is no process in gene order evolution which we can reasonably assume *a priori* to be neutral and use to test for evolutionary constraint. However, under the expectation that gene order evolution is mostly neutral, supported by the success of the neutral CBM in describing mammalian gene order evolution, we can take the parameters inferred for the CBM as reasonable descriptions of neutral evolution. Even though the CBM parameters are inferred from gene order evolution at both neutrally-evolving and constrained genomic regions, if most gene order evolution is neutral then the CBM is largely fit to neutral evolutionary processes.

To account for specific biases in evolutionary breakpoint rates, 2-cut rates can be reweighted in SASQUATCH for each synteny block, allowing one to explore how differences in 3D genome structure, epigenetics, or other factors account for gene order evolutionary dynamics. As described below, we examine how re-weighting synteny blocks by their mean inter-gene distances in the human genome, correcting for apparently non-neutral evolution due to differences in inter-gene distances, affects the output of SASQUATCH.

### 2.4 SASQUATCH detects evolutionary constraints on gene order in mammals

We applied SASQUATCH to the 894 previously identified microsynteny blocks [33] between *Homo sapiens* and *Didelphis virginiana* (possum or Virginia opossum). We chose the human genome to make use of the GENCODE [51] reference annotation in addition to functional genomics data, and we chose a marsupial to find blocks of genes that may be relevant to all mammals (excluding monotremes). We note that the choice of gene blocks to test is independent of SASQUATCH as a method, and that any ordered set of mammalian genes present in the genomic dataset can be tested for evolutionary constraint. We used an uncorrected significance criterion with *α* = 0.05 for tests of evolutionary constraint in gene blocks, rather than correcting for multiple hypothesis testing. While this approach is generally inappropriate for testing multiple hypotheses, SASQUATCH is meant as an initial screening tool to identify candidate gene blocks that may be under evolutionary constraint, with further evidence supporting initial conclusions. The distribution of *p*_b_ over all 894 blocks was nearly uniform (Fig. S6a), as expected from the probability integral transform. This indicates that the distributions from which mean conservation times for the 894 microsynteny blocks were sampled is in fact similar to our theoretical distributions *P* (*T*).

Constrained gene blocks are spread across the human genome with the exception of chromosomes 4, 6, 7, 13, 18, and X (Fig. 4a). We found a total of 41 constrained gene blocks containing a total of 1,026 genes, 5.14% of the genes in the human genome annotation. While this number is in close agreement with previous work [6], here this number largely reflects our choice of *α* (Fig. S6b). Constrained blocks contain over twice as many genes on average than unconstrained genes (Fig. 4b, *p ≤* 0.05, one-sided Welch’s t-test). We note that shorter blocks of genes are more difficult to identify as constrained due to their higher survival probabilities (Eq. 6). This means that if a short gene block that is truly under evolutionary constraint is missing from only a small number of genomes due to assembly errors, it can be classified by SASQUATCH as unconstrained.

**Figure 4:**
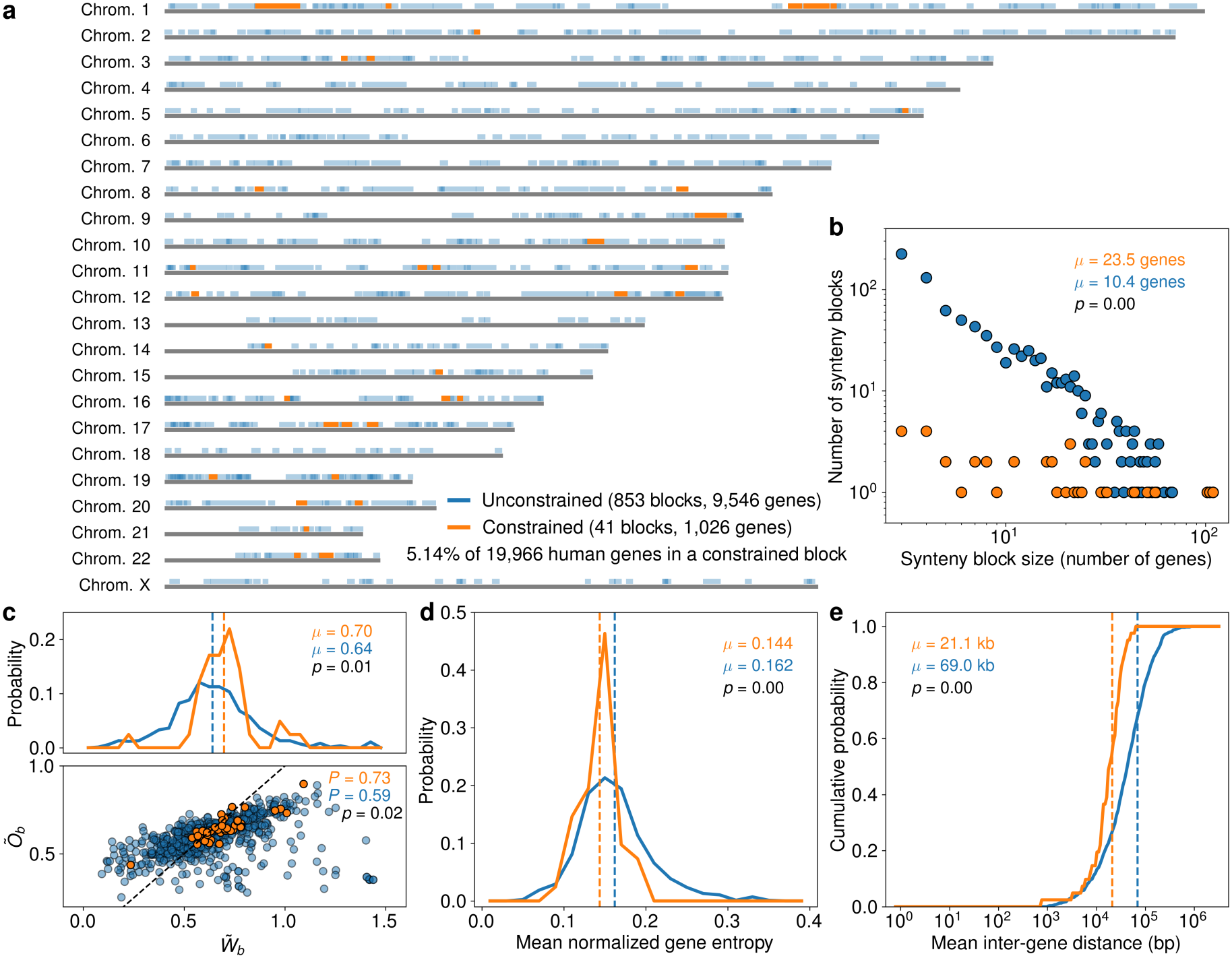
Evolutionary constraints on gene order in mammals. **a** Microsynteny blocks from the human vs. possum comparison, mapped onto the human genome. Unconstrained synteny blocks (p_*b*_ > 0.05) are shown in blue while constrained synteny blocks (p_*b*_ *≤* 0.05) are shown in orange. This color scheme applies to the entire figure. **b** Synteny block size distributions for constrained and unconstrained synteny blocks. The mean constrained synteny block size is over two times that of the mean unconstrained synteny block size (p *≤* 0.05, one-sided Welch’s t-test). **c** Top, probability distributions of corrected within-block gene expression correlation factors 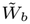 for constrained and unconstrained synteny blocks. Constrained blocks have a larger 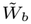 on average than unconstrained blocks (p *≤* 0.05, one-sided Welch’s t-test), indicating that constrained blocks have a greater degree of within-block gene expression correlation across human cell lines. Bottom, scatter plots of corrected within-block gene expression correlation factors 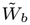 with corrected without-block gene expression correlation factors *Õ*_*b*_ for constrained and unconstrained synteny blocks. The black dashed line indicates 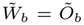. Constrained synteny blocks are more likely to have 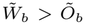 than unconstrained synteny blocks (p *≤* 0.05, one-sided Welch’s t-test), suggesting that constrained synteny blocks are more likely to have stronger internal co-expression than co-expression with genes outside the synteny block. **d** Probability distributions of mean normalized gene entropies for constrained and unconstrained blocks. On average, constrained blocks have a smaller mean normalized gene entropy than unconstrained blocks (p *≤* 0.05, one-sided Welch’s t-test), meaning that genes in constrained blocks are more conserved on average. **e** Cumulative distribution functions of the mean inter-gene distances for constrained and unconstrained synteny blocks. Constrained synteny blocks have significantly smaller mean inter-gene distances on average than unconstrained blocks by a factor of ∼ 3 (p *≤* 0.05, one-sided Welch’s t-test).

Reasoning that blocks of genes under evolutionary constraint may be more co-regulated than unconstrained blocks of genes, we next tested whether the degree of co-expression differed between constrained and unconstrained gene blocks. We used gene expression data from 71 human cell lines from the ENCODE consortium [52, 53, 54]. For each gene block, we measured the root mean squared correlation between genes within the block 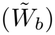 and between genes in the block and outside the block but on the same chromosome (*Õ*_b_) in the human genome, corrected for the distance between genes (see Methods for details). The within-block correlation factor 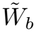 was on average larger for constrained blocks (Fig. 4c, *p ≤* 0.05, one-sided Welch’s t-test), while the fraction of constrained blocks with 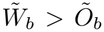 was also larger for constrained blocks than unconstrained blocks (Fig. 4c, *p ≤* 0.05, one-sided Welch’s t-test). These results are consistent with gene blocks identified by SASQUATCH truly being under evolutionary constraint, possibly due to co-regulation.

We next tested whether genes within constrained gene blocks were on average more conserved that genes in unconstrained gene blocks. We aligned each human gene in each human-possum synteny block with all other homologous genes in all species identified with the human gene through synteny. For each column of each multiple sequence alignment with less than 25% gaps, we calculated the normalized entropy (see Methods for details), and averaged over all eligible columns for each gene. For each synteny block, we then averaged the gene normalized entropies. Constrained gene blocks contained more conserved genes on average as compared with unconstrained gene blocks (Fig. 4d, *p ≤* 0.05, one-sided Welch’s t-test), where a lower mean normalized entropy indicates that the genes within blocks are more conserved. This suggests that on average, genes within constrained gene blocks may be under more intense purifying selection.

The CBM assumes complete neutrality across all inter-gene regions, even though inter-gene regions can vary substantially in size (Fig. S7) and there is a clear relationship between inter-gene distances in microsynteny blocks and the number of genomes containing those blocks (Figs. S8). The simplest explanation for constraints on gene order is that gene blocks with smaller inter-gene distances are more likely to be conserved than gene blocks with larger inter-gene distances [55, 56, 57]. We found that constrained gene blocks indeed tend to have shorter average inter-gene distances in the human genome as compared with unconstrained gene blocks (Fig. 4e, *p ≤* 0.05, one-sided Welch’s t-test). To test whether the co-expression and gene conservation results are due to the small inter-gene regions of constrained blocks, we selected the 41 synteny blocks with the smallest mean inter-gene distances in the human genome from the 894 total human vs. possum synteny blocks. We then compared these 41 synteny blocks with the remaining 853 synteny blocks as in Fig. 4c-d, finding no difference in mean values of 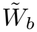 or fraction of blocks with 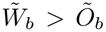 and larger mean normalized gene entropy for the 41 synteny blocks (Fig. S9, *p ≤* 0.05, one-sided Welch’s t-tests). This suggests that the high degree of co-expression and conservation of genes within constrained blocks is not purely a consequence of shorter inter-gene distances.

We also scale 2-cut rates for each gene block according to mean inter-gene distances, so that 2-cut rates increase with mean inter-gene distance (see Methods for details), and rerun SASQUATCH on the human vs. possum synteny blocks. This process yielded 16 constrained gene blocks, 11 of which were also found without scaling rates. The constrained gene blocks after scaling rates have more genes within them and have larger inter-gene regions than the original constrained blocks (Fig. S10), although the difference in mean inter-gene distance between scaled constrained and scale unconstrained blocks is insignificant (*p >* 0.05, one-sided Welch’s t-tests). Genes within scaled constrained gene blocks are more conserved than scaled unconstrained gene blocks, as with unscaled gene blocks. (Fig. S10). However, after scaling rates, constrained gene blocks are not significantly different in their gene co-expression from unconstrained gene blocks (Fig. S10).

Previous work has suggested that genes involved in similar biological processes can cluster together in eukaryotic genomes [58, 59, 60, 61, 3]. In order to test for enrichment of genes with shared functions in constrained gene blocks, we performed gene ontology enrichment tests [62, 63] using Fisher’s exact test implemented in GOATOOLS [64] for each of the 41 constrained gene blocks with the total pool of genes in unconstrained gene blocks as the background. Using the Benjamini-Hochberg false discovery rate correction for multiple hypothesis testing [65] and *α* = 0.05, we found very few constrained gene blocks with significant enrichment of biological process gene ontology classifications (Fig. S11). One constrained gene block was enriched for protein transport from the ciliary membrane to plasma membrane (GO:1903445), another was enriched for ATP export (GO:1904669), and a third block was enriched for both synapse pruning (GO:0098883) and cell junction disassembly (GO:0150146).

## 3 Discussion

The branch-dependent CBM and SASQUATCH together enable theoretically-grounded tests of evolutionary constraints on gene order. The branch-dependent CBM fits |*S*|(|*S*| *−* 1)*/*2 synteny block size distributions with 4(|*S*| *−* 1) parameters, producing a compact description of neutral gene order evolution which can be repurposed to estimate phylogenetic tree topologies, although it will perform best using distantly related species. Once the CBM is fit to a dataset, SASQUATCH has a small computational footprint, allowing for rapid screening of candidate blocks of genes using phylogenetic information about gene blocks implied by comparative analyses.

Using SASQUATCH, we identified gene blocks that are likely under selection to maintain their order in mammals. These gene blocks contain more highly co-expressed genes than unconstrained gene blocks, as would be expected for gene blocks under selection for their order. Interestingly, genes within constrained gene blocks were also more conserved on average than within unconstrained blocks. These results, together with the close match between the neutral branch-dependent CBM and the microsynteny data, are consistent with previous findings of mostly-neutral gene order evolution [6, 4, 3]. Our approach is similar to that used by Ling *et al*. [20], who sought to determine evolutionary constraints on bacterial gene clusters. For a conserved cluster of *n* genes, they randomly chose 1,000 *n* gene clusters from a single genome that also contained the conserved gene cluster and found the empirical distribution of total conservation times. This empirical distribution contains information about a mixture of gene clusters with different origin nodes in the species tree. That is, a randomly chosen gene cluster could have originated in the immediate ancestral node of the species it was sampled from, all the way to the root of the species tree for all species in the analysis. On the other hand, SASQUATCH compares an *n* gene block with the theoretical distribution of conservation times derived from the CBM for *n* gene blocks sharing the same origin node in the species tree (Fig. S2), providing a more appropriate test of evolutionary constraint.

SASQUATCH has several limitations. First, SASQUATCH is sensitive to genome assembly errors, given its reliance on microsynteny. However, assembly errors will increase both inferred breakpoint rates and losses of observed gene blocks, so that the overall effects of assembly errors on SASQUATCH results are unclear. Second, constraints on gene order may also be less strict than those suggested by microsynteny. The exact ordering of genes may be less important than some combination of the physical and genomic distance between genes as determined by long-range gene regulation [66, 67]. Our approach can be adapted to use gene clusters rather than gene blocks. Even so, microsynteny can serve as a proxy for conservation of regulatory interactions such that studying microsynteny is useful for understanding the evolution of regulatory architecture [9].

Further work is needed to account for specific non-selective and selective sources of constraint on gene order. We have demonstrated how scaling breakpoint rates by mean inter-gene distances within gene blocks can account for this source of non-selective bias [55, 56, 57], although it is unclear if there are more appropriate transformations of breakpoint rates. Similar approaches can be taken to include the effects of sequence composition, 3D genome organization, and local density of cis-regulatory elements.

## 4 Methods

### 4.1 Genome assemblies, annotations, and microsynteny

We used the same genome annotations and synteny analysis as in our previous work [19, 33]. Briefly, we used genome annotations for 191 mammals and 1 bird from the DNA Zoo [68], created with MAKER2 [69], together with GENCODE human genome annotation v43 and mouse genome annotation v32 [51]. We excluded Y chromosomes and mitochondrial DNA from our analysis. Using OrthoFinder 2 [46, 49], we determined orthogroups and inferred a rooted species tree [47, 48]. We ran the APES algorithm [33] to infer microsynteny between all pairs of genomes in our dataset from dot plots. Python code is available at https://github.com/DiPierroLab/GenomicTools. Details about the exact genomes used in this study are available in a Zenodo repository from our previous work [70].

### 4.2 Fitting the branch-dependent CBM

To fit the branch-dependent CBM, we calculated the average Kullback-Liebler divergence between observed synteny block size distributions and theoretical distributions across all unique pairs of species

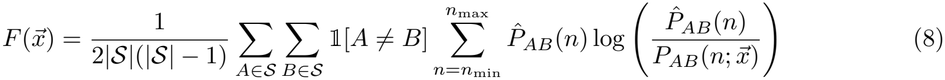

where 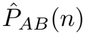 is the observed distribution between species *A* and *B* and

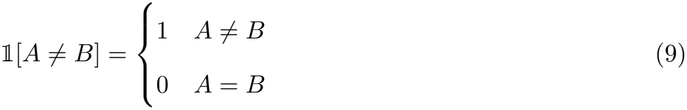

The maximum synteny block size, *n*_max_, is determined by the largest synteny block between each species pair. We adopt the convention that 0 *·* log(0) = 0. To fit our model, we minimized 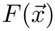 using the sequential least squares programming algorithm [71] implemented in Scipy [72], calculating the gradient of 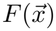 explicitly. We first fit the branch-independent model, initiating optimization from 500 independently sampled initial parameter vectors with each component chosen independently from a uniform distribution over the interval [10^*−*3^, 10]. The resulting pair of parameters *γ*^⋆^ and *θ*^⋆^ that achieved the minimum value of 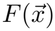 was chosen, and we then fit the branch-dependent model starting from this vector, that is *γ*_l_ = *γ*^⋆^ and *θ*_l_ = *θ*^⋆^ for all branches. We also fit the branch-dependent model starting from 600 independently sampled initial parameter vectors in the same manner as for the branch-independent model. The branch-dependent parameters found from optimization with the branch-independent parameters as an initial condition achieved the smallest value of 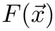 and were chosen as an estimate of the optimal branch-dependent parameters. For all optimization runs, all parameters were constrained to remain within the interval [10^*−*3^, 10].

### 4.3 Identifying signs of evolutionary constraint

To detect evolutionary constraint on a gene block of *n* genes, we determine whether the gene block has been conserved over a longer evolutionary time than is expected by the CBM. To do this, we first find whether the gene block is present in the given order (modulo a global reversal of order) in each of the genomes in our dataset, and encode this information into the vector

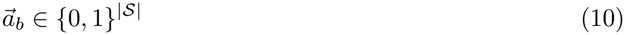

where each entry indicates whether a genome contains (1) or does not contain (0) the gene block. We then take the most recent common ancestor of all genomes containing the gene block, and re-root the species tree at this node for use in all analysis of the specific gene block. Using the survival probabilities for each branch (Eq. 6), we can calculate the probability that the gene block was conserved over a time *T* subs/site given the observed presence and absence vector 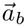, which we write as 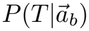. The expected conservation time for block *b* is then

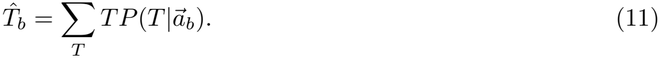

We then use the unconditional distribution over *T* , *P* (*T*), to calculate the probability of a block of *n* genes surviving at least as long as 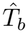

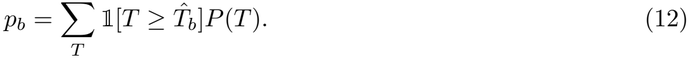

If *p*_b_ *≤ α*, we conclude that the gene block may be under evolutionary constraint. Because SASQUATCH is meant to identify candidate blocks of genes under evolutionary constraint to be tested through other means, we do not use corrections for multiple hypothesis testing. For more detail, see the Supplementary Information.

### 4.4 Accounting for specific sources of evolutionary breakpoint bias

When testing a block of genes for signs of evolutionary constraint, we can scale 2-cut rates, *γ*_l_, to account for different sources of non-neutrality in evolutionary breakpoint formation in each specific gene block. This could include the average signal of some epigenetic marker, Hi-C contact probability, or inter-gene distance, where the average is taken over the whole block.

Here, for example, we account for the influence of inter-gene distance by scaling all 2-cut rates individually for each microsynteny block. To estimate the mean inter-gene distance within the ancestral gene block for each human vs. possum microsynteny block, we calculate the mean inter-gene distance for block *b* in the human

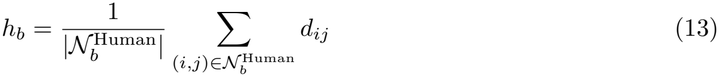

and possum genomes

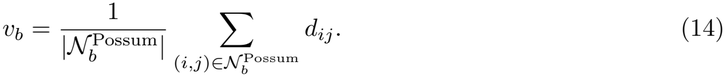

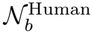 is the set of all neighboring gene pairs within block *b* as found in the human genome, 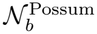 is the same set but in the possum genome, and *d*_ij_ is the inter-gene distance in basepairs between genes *i* and *j*. To find the scaling factor, we use the power law relationship found by Berthelot *et al*. [18] relating ancestral inter-gene distance to breakpoint rate, yielding

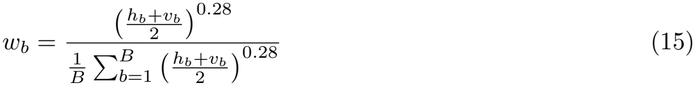

where we have divided by the mean estimated rate over all *B* human vs. possum microsynteny blocks. The constant *a* from Berthelot *et al*. [18] cancels out. We can then scale 2-cut rates according to

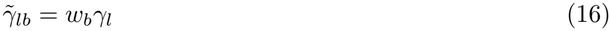

We then have an adjusted survival probability for block *b* on branch *l*

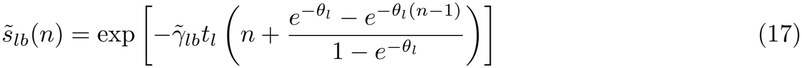

with which we then calculate 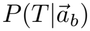 and *P* (*T*) as with the unadjusted case.

### 4.5 Choosing candidate sets of genes for statistical testing

We chose blocks of genes according to the microsynteny between *H. sapiens* and *D. virginiana* for testing with SASQUATCH. Synteny blocks identified as constrained by SASQUATCH among these candidates are likely to represent evolutionary constraints across all mammals excluding monotremes.

### 4.6 Forward simulations

We ran forward simulations of genome evolution according to the branch-dependent CBM as in our previous work [19], except with branch-dependent parameters. We initiated simulations with 20 chromosomes per genome, where each chromosome contained 1,000 genes. Parameters and branch lengths were randomly sampled from uniform distributions over the intervals [0.25, 1] for *γ*_l_, [10^*−*3^, 0.5] for *θ*_l_, and [10^*−*2^, 10^*−*1^] for *t*_l_. The results are shown in Fig. S1.

We also ran simulations of the synteny block loss process to compare with our analytical results. We set the state of a gene block as 1 at the root of the species tree and traversed the tree upwards, with loss of a gene block along each branch occurring according to 1 *− s*_l_(*n*) (Eq. 6). These simulations yielded total conservation time distributions in close agreement with the approximate theoretical distributions (Fig. S2).

### 4.7 Gene conservation analysis

To measure gene conservation within synteny blocks, we calculated the mean normalized Shannon entropy as follows. For each human TDEC in each human-possum synteny block, we aligned all corresponding homologous genes in synteny with the TDEC in all other 193 species using Clustal Omega [73], including all paralogs related through tandem duplication in any species. We then filtered out columns with less than 25% gaps, calculated the normalized Shannon entropy for each column, and averaged over all eligible columns to find *H*^(g)^ for gene family *g*

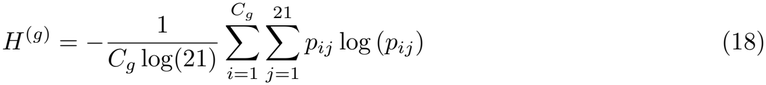

where *C*_g_ is the number of columns in the multiple sequence alignment for gene *g* with less than 25% gaps and *p*_ij_ is the frequency of amino acid *j* (including gaps) in column *i* with

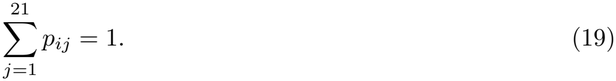

For synteny block *b* we then average over all genes within it *G*_b_

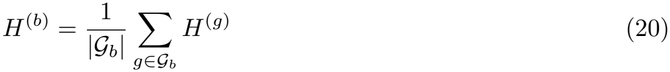

to find the mean normalized entropy. We further average *H*^(b)^ over all blocks in subsets of the human-possum synteny blocks to find the mean values reported in Fig. 4.

### 4.8 Gene expression analysis

We used human gene expression data from the 71 tissues listed in our previous work [33], downloaded from the ENCODE project [52, 53, 54] using RNAget [74]. See Moffett, Falcón-Cortés, and Di Pierro (2026) [33] and the associated Zenodo repository [70] for details and a list of downloaded files.

For each microsynteny block between human and possum, we analyzed human gene expression as follows. We define *y*_gur_ as the RNA transcripts per million (TPM) for gene *g* in tissue *u* for replicate experiment *r*. For each gene in each tissue, we average the TPM over each replicate to find

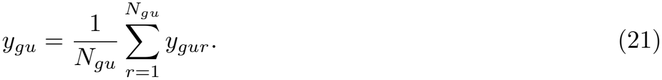

We then calculate the Pearson correlation of expression between genes *g* and *g*^*′*^ according to

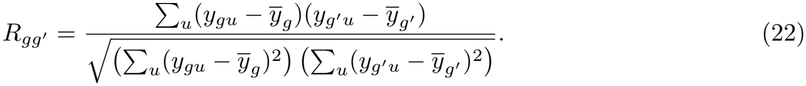

where 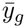 is the mean expression for gene *g* over tissues. Expression data for some genes was missing, in this case these genes were left out of the analysis while the microsynteny blocks containing them were retained. We then calculated the root mean squared correlation between distinct genes within each synteny block *b*

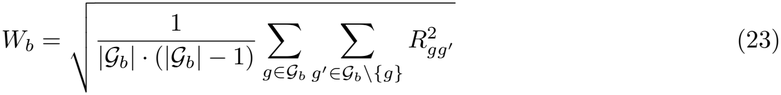

where *G*_b_ is the set of all human genes in synteny block *b*. We also calculate the root mean squared correlation between genes in each synteny block *b* and all other genes on the same chromosome, *G*_Chrom_ \ *G*_b_, according to

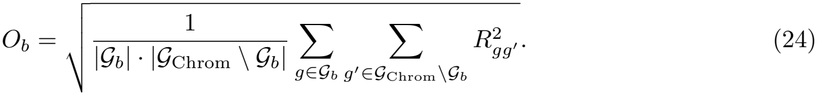

To account for gene expression correlation as a function of distance, we calculate the mean squared correlation between all pairs of genes in the human genome *G* that are *d* genes apart, where *d* = 1 means two genes are immediately adjacent

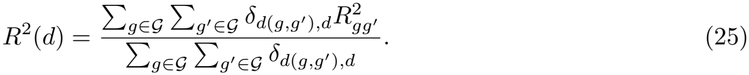

We then calculate the adjusted *W*_b_ and *O*_b_ according to

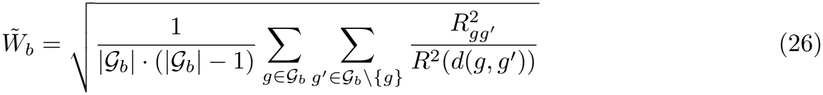

and

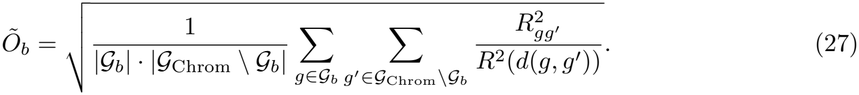

## 5 Acknowledgments

We thank the members of the Nuclear Physics working group in the Center for Theoretical Biological Physics for valuable discussion. We also thank Andrea Falcón-Cortés for help with the microsynteny data. Unpublished genome assemblies and sequencing data for all species are used with permission from the DNA Zoo Consortium (dnazoo.org). This research was supported by the National Science Foundation through the awards PHY-2412651 and PHY-2019745, and by the National Institute of General Medical Sciences of the NIH under award R35-GM146852. The content is solely the responsibility of the authors and does not necessarily represent the official views of the funding agencies.

## References

[1] Laurence D Hurst, Elizabeth JB Williams, and Csaba Pál. Natural selection promotes the conservation of linkage of co-expressed genes. Trends in Genetics, 18(12):604–606, 2002.

[2] Marcela Davila Lopez, Juan Jose Martinez Guerra, and Tore Samuelsson. Analysis of gene order conservation in eukaryotes identifies transcriptionally and functionally linked genes. PLOS One, 5(5):e10654, 2010.

[3] Yuanning Li, Hongyue Liu, Jacob L Steenwyk, Abigail L LaBella, Marie-Claire Harrison, Marizeth Groenewald, Xiaofan Zhou, Xing-Xing Shen, Tao Zhao, Chris Todd Hittinger, et al. Contrasting modes of macro and microsynteny evolution in a eukaryotic subphylum. Current Biology, 32(24):5335–5343, 2022.

[4] Evgeny M Zdobnov and Peer Bork. Quantification of insect genome divergence. Trends in Genetics, 23(1):16–20, 2007.

[5] Gregory AC Singer, Andrew T Lloyd, Lukasz B Huminiecki, and Kenneth H Wolfe. Clusters of co-expressed genes in mammalian genomes are conserved by natural selection. Molecular Biology and Evolution, 22(3):767–775, 2005.

[6] Marie Sémon and Laurent Duret. Evolutionary origin and maintenance of coexpressed gene clusters in mammals. Molecular Biology and Evolution, 23(9):1715–1723, 2006.

[7] Jaebum Kim, Marta Farré, Loretta Auvil, Boris Capitanu, Denis M Larkin, Jian Ma, and Harris A Lewin. Reconstruction and evolutionary history of eutherian chromosomes. Proceedings of the National Academy of Sciences, U.S.A., 114(27):E5379–E5388, 2017.

[8] Joana Damas, Marco Corbo, Jaebum Kim, Jason Turner-Maier, Marta Farré, Denis M Larkin, Oliver A Ryder, Cynthia Steiner, Marlys L Houck, Shaune Hall, et al. Evolution of the ancestral mammalian karyotype and syntenic regions. Proceedings of the National Academy of Sciences, U.S.A., 119(40):e2209139119, 2022.

[9] Manuel Irimia, Ignacio Maeso, Scott W Roy, and Hunter B Fraser. Ancient cis-regulatory constraints and the evolution of genome architecture. Trends in Genetics, 29(9):521–528, 2013.

[10] Oleg Simakov, Jessen Bredeson, Kodiak Berkoff, Ferdinand Marletaz, Therese Mitros, Darrin T Schultz, Brendan L O’Connell, Paul Dear, Daniel E Martinez, Robert E Steele, et al. Deeply conserved synteny and the evolution of metazoan chromosomes. Science Advances, 8(5):eabi5884, 2022.

[11] Denis M Larkin, Greg Pape, Ravikiran Donthu, Loretta Auvil, Michael Welge, and Harris A Lewin. Breakpoint regions and homologous synteny blocks in chromosomes have different evolutionary histories. Genome Research, 19(5):770–777, 2009.

[12] Hiroshi Kikuta, Mary Laplante, Pavla Navratilova, Anna Z Komisarczuk, Pär G Engström, David Fredman, Altuna Akalin, Mario Caccamo, Ian Sealy, Kerstin Howe, et al. Genomic regulatory blocks encompass multiple neighboring genes and maintain conserved synteny in vertebrates. Genome Research, 17(5):545–555, 2007.

[13] Pär G Engström, Shannan J Ho Sui, Øyvind Drivenes, Thomas S Becker, and Boris Lenhard. Genomic regulatory blocks underlie extensive microsynteny conservation in insects. Genome Research, 17(12):1898–1908, 2007.

[14] Andrew L Hufton, Susanne Mathia, Helene Braun, Udo Georgi, Hans Lehrach, Martin Vingron, Albert J Poustka, and Georgia Panopoulou. Deeply conserved chordate noncoding sequences preserve genome synteny but do not drive gene duplicate retention. Genome Research, 19(11):2036–2051, 2009.

[15] Manuel Irimia, Juan J Tena, Maria S Alexis, Ana Fernandez-Miñan, Ignacio Maeso, Ozren Bogdanović, Elisa de la Calle-Mustienes, Scott W Roy, José L Gómez-Skarmeta, and Hunter B Fraser. Extensive conservation of ancient microsynteny across metazoans due to cis-regulatory constraints. Genome Research, 22(12):2356–2367, 2012.

[16] Joseph H Nadeau and Benjamin A Taylor. Lengths of chromosomal segments conserved since divergence of man and mouse. Proceedings of the National Academy of Sciences, U.S.A., 81(3):814–818, 1984.

[17] Priscila Biller, Laurent Guéguen, Carole Knibbe, and Eric Tannier. Breaking good: accounting for fragility of genomic regions in rearrangement distance estimation. Genome Biology and Evolution, 8(5):1427–1439, 2016.

[18] Camille Berthelot, Matthieu Muffato, Judith Abecassis, and Hugues Roest Crollius. The 3d organization of chromatin explains evolutionary fragile genomic regions. Cell Reports, 10(11):1913–1924, 2015.

[19] AS Moffett and M Di Pierro. Random, fragile, or correlated: Mechanisms of synteny decay in mammals. Proceedings of the National Academy of Sciences, U.S.A., 123(43):e2605030123, 2026.

[20] Xu Ling, Xin He, and Dong Xin. Detecting gene clusters under evolutionary constraint in a large number of genomes. Bioinformatics, 25(5):571–577, 2009.

[21] Pavel Pevzner and Glenn Tesler. Human and mouse genomic sequences reveal extensive breakpoint reuse in mammalian evolution. Proceedings of the National Academy of Sciences, U.S.A., 100(13):7672–7677, 2003.

[22] Jeffrey A Bailey, Robert Baertsch, W James Kent, David Haussler, and Evan E Eichler. Hotspots of mammalian chromosomal evolution. Genome Biology, 5(4):R23, 2004.

[23] Aurora Ruiz-Herrera, Jose Castresana, and Terence J Robinson. Is mammalian chromosomal evolution driven by regions of genome fragility? Genome Biology, 7(12):1–16, 2006.

[24] Hanno Hinsch and Sridhar Hannenhalli. Recurring genomic breaks in independent lineages support genomic fragility. BMC Evolutionary Biology, 6(1):90, 2006.

[25] Qian Peng, Pavel A Pevzner, and Glenn Tesler. The fragile breakage versus random breakage models of chromosome evolution. PLOS Computational Biology, 2(2):e14, 2006.

[26] Max A Alekseyev and Pavel A Pevzner. Are there rearrangement hotspots in the human genome? PLOS Computational Biology, 3(11):e209, 2007.

[27] Joseph Felsenstein. Evolutionary trees from DNA sequences: a maximum likelihood approach. Journal of Molecular Evolution, 17(6):368–376, 1981.

[28] Joseph Felsenstein. Inferring phylogenies. Sinauer, 2004.

[29] Nick Goldman and Ziheng Yang. A codon-based model of nucleotide substitution for protein-coding DNA sequences. Molecular Biology and Evolution, 11(5):725–736, 1994.

[30] Spencer V Muse and Brandon S Gaut. A likelihood approach for comparing synonymous and nonsynonymous nucleotide substitution rates, with application to the chloroplast genome. Molecular Biology and Evolution, 11(5):715–724, 1994.

[31] Yupeng Wang, Haibao Tang, Jeremy D Debarry, Xu Tan, Jingping Li, Xiyin Wang, Tae-ho Lee, Huizhe Jin, Barry Marler, Hui Guo, et al. MCScanX: a toolkit for detection and evolutionary analysis of gene synteny and collinearity. Nucleic Acids Research, 40(7):e49–e49, 2012.

[32] Dannie Durand and David Sankoff. Tests for gene clustering. In Proceedings of the Sixth Annual International Conference on Computational Biology, pages 144–154, 2002.

[33] Alexander S Moffett, Andrea Falcón-Cortés, and Michele Di Pierro. Quantifying the influence of genetic context on duplicated mammalian genes. Molecular Biology and Evolution, 43(6):msag122, 2026.

[34] Matthieu Muffato, Alexandra Louis, Nga Thi Thuy Nguyen, Joseph Lucas, Camille Berthelot, and Hugues Roest Crollius. Reconstruction of hundreds of reference ancestral genomes across the eukaryotic kingdom. Nature Ecology & Evolution, 7(3):355–366, 2023.

[35] Charles Bernard, Yannis Nevers, Naga Bhushana Rao Karampudi, Kimberly J Gilbert, Clément Train, Alex Warwick Vesztrocy, Natasha Glover, Adrian Altenhoff, and Christophe Dessimoz. EdgeHOG: a method for fine-grained ancestral gene order inference at large scale. Nature Ecology & Evolution, 9(10):1951–1961, 2025.

[36] Robert M Ziff and ED McGrady. The kinetics of cluster fragmentation and depolymerisation. Journal of Physics A: Mathematical and General, 18(15):3027, 1985.

[37] Florian Massip and Peter F Arndt. Neutral evolution of duplicated dna: An evolutionary stick-breaking process causes scale-invariant behavior. Physical Review Letters, 110(14):148101, 2013.

[38] Peter F Arndt. Sequential and continuous time stick-breaking. Journal of Statistical Mechanics: Theory and Experiment, 2019(6):064003, 2019.

[39] Gur Sevillya, Daniel Doerr, Yael Lerner, Jens Stoye, Mike Steel, and Sagi Snir. Horizontal gene transfer phylogenetics: a random walk approach. Molecular Biology and Evolution, 37(5):1470–1479, 2020.

[40] Guy Katriel, Udi Mahanaymi, Shelly Brezner, Noor Kezel, Christoph Koutschan, Doron Zeilberger, Mike Steel, and Sagi Snir. Gene transfer-based phylogenetics: analytical expressions and additivity via birth–death theory. Systematic Biology, 72(6):1403–1417, 2023.

[41] Sagi Snir, Yuri Wolf, Shelly Brezner, Eugene Koonin, and Mike Steel. On the distribution of synteny blocks under a neutral model of genome dynamics. In RECOMB International Workshop on Comparative Genomics, pages 173–188. Springer, 2024.

[42] Shelly Brezner, Sofya K Garushyants, Yuri I Wolf, Eugene V Koonin, and Sagi Snir. Evolution of gene order in prokaryotes is driven primarily by gene gain and loss. Proceedings of the National Academy of Sciences, U.S.A., 122(24):e2502752122, 2025.

[43] Sagi Snir, Yuri I Wolf, Shelly Brezner, Eugene V Koonin, and Mike Steel. On the distribution of synteny block lengths in prokaryote genomes under a neutral model of genome dynamics. Journal of Computational Biology, page 15578666261491602, 2026.

[44] Krister M Swenson and Mathieu Blanchette. Large-scale mammalian genome rearrangements coincide with chromatin interactions. Bioinformatics, 35(14):i117–i126, 2019.

[45] Jaime Huerta-Cepas, François Serra, and Peer Bork. ETE 3: reconstruction, analysis, and visualization of phylogenomic data. Molecular Biology and Evolution, 33(6):1635–1638, 2016.

[46] David M Emms and Steven Kelly. OrthoFinder: solving fundamental biases in whole genome comparisons dramatically improves orthogroup inference accuracy. Genome Biology, 16(1):1–14, 2015.

[47] David M Emms and Steven Kelly. STRIDE: species tree root inference from gene duplication events. Molecular Biology and Evolution, 34(12):3267–3278, 2017.

[48] DM Emms and Steven Kelly. STAG: species tree inference from all genes. bioRxiv, page 267914, 2018.

[49] David M Emms and Steven Kelly. OrthoFinder: phylogenetic orthology inference for comparative genomics. Genome Biology, 20:1–14, 2019.

[50] Peter JA Cock, Tiago Antao, Jeffrey T Chang, Brad A Chapman, Cymon J Cox, Andrew Dalke, Iddo Friedberg, Thomas Hamelryck, Frank Kauff, Bartek Wilczynski, et al. Biopython: freely available Python tools for computational molecular biology and bioinformatics. Bioinformatics, 25(11):1422, 2009.

[51] Adam Frankish, Mark Diekhans, Anne-Maud Ferreira, Rory Johnson, Irwin Jungreis, Jane Loveland, Jonathan M Mudge, Cristina Sisu, James Wright, Joel Armstrong, et al. GENCODE reference annotation for the human and mouse genomes. Nucleic Acids Research, 47(D1):D766–D773, 2019.

[52] ENCODE Project Consortium. An integrated encyclopedia of DNA elements in the human genome. Nature, 489(7414):57, 2012.

[53] Yunhai Luo, Benjamin C Hitz, Idan Gabdank, Jason A Hilton, Meenakshi S Kagda, Bonita Lam, Zachary Myers, Paul Sud, Jennifer Jou, Khine Lin, et al. New developments on the Encyclopedia of DNA Elements (ENCODE) data portal. Nucleic Acids Research, 48(D1):D882–D889, 2020.

[54] Benjamin C Hitz, Lee Jin-Wook, Otto Jolanki, Meenakshi S Kagda, Keenan Graham, Paul Sud, Idan Gabdank, J Seth Strattan, Cricket A Sloan, Timothy Dreszer, et al. The ENCODE uniform analysis pipelines. bioRxiv, 2023.

[55] Csaba Pál and Laurence D Hurst. Evidence for co-evolution of gene order and recombination rate. Nature Genetics, 33(3):392–395, 2003.

[56] Juan F Poyatos and Laurence D Hurst. The determinants of gene order conservation in yeasts. Genome Biology, 8(11):R233, 2007.

[57] Claire Lemaitre, Lamia Zaghloul, Marie-France Sagot, Christian Gautier, Alain Arneodo, Eric Tannier, and Benjamin Audit. Analysis of fine-scale mammalian evolutionary breakpoints provides new insight into their relation to genome organisation. BMC Genomics, 10(1):335, 2009.

[58] Jennifer M Lee and Erik LL Sonnhammer. Genomic gene clustering analysis of pathways in eukaryotes. Genome Research, 13(5):875–882, 2003.

[59] Gangman Yi, Sing-Hoi Sze, and Michael R Thon. Identifying clusters of functionally related genes in genomes. Bioinformatics, 23(9):1053–1060, 2007.

[60] Fátima Al-Shahrour, Pablo Minguez, Tomás Marqués-Bonet, Elodie Gazave, Arcadi Navarro, and Joaquín Dopazo. Selection upon genome architecture: conservation of functional neighborhoods with changing genes. PLOS Computational Biology, 6(10):e1000953, 2010.

[61] Annelyse Thévenin, Liat Ein-Dor, Michal Ozery-Flato, and Ron Shamir. Functional gene groups are concentrated within chromosomes, among chromosomes and in the nuclear space of the human genome. Nucleic Acids Research, 42(15):9854–9861, 2014.

[62] Michael Ashburner, Catherine A Ball, Judith A Blake, David Botstein, Heather Butler, J Michael Cherry, Allan P Davis, Kara Dolinski, Selina S Dwight, Janan T Eppig, et al. Gene Ontology: tool for the unification of biology. Nature Genetics, 25(1):25–29, 2000.

[63] The Gene Ontology Consortium. The Gene Ontology knowledgebase in 2026. Nucleic Acids Research, 54(D1):D1779–D1792, 2026.

[64] Drew V Klopfenstein, Liangsheng Zhang, Brent S Pedersen, Fidel Ramírez, Alex Warwick Vesztrocy, Aurélien Naldi, Christopher J Mungall, Jeffrey M Yunes, Olga Botvinnik, Mark Weigel, et al. GOATOOLS: A Python library for Gene Ontology analyses. Scientific Reports, 8(1):10872, 2018.

[65] Yoav Benjamini and Yosef Hochberg. Controlling the false discovery rate: a practical and powerful approach to multiple testing. Journal of the Royal Statistical Society: Series B (Methodological), 57(1):289–300, 1995.

[66] Amartya Sanyal, Bryan R Lajoie, Gaurav Jain, and Job Dekker. The long-range interaction landscape of gene promoters. Nature, 489(7414):109–113, 2012.

[67] Katherine M Lelli, Matthew Slattery, and Richard S Mann. Disentangling the many layers of eukaryotic transcriptional regulation. Annual Review of Genetics, 46(1):43–68, 2012.

[68] Olga Dudchenko, Sanjit S Batra, Arina D Omer, Sarah K Nyquist, Marie Hoeger, Neva C Durand, Muhammad S Shamim, Ido Machol, Eric S Lander, Aviva Presser Aiden, and Erez Lieberman Aiden. De novo assembly of the Aedes aegypti genome using Hi-C yields chromosome-length scaffolds. Science, 356(6333):92–95, 2017.

[69] Carson Holt and Mark Yandell. MAKER2: an annotation pipeline and genome-database management tool for second-generation genome projects. BMC Bioinformatics, 12(1):1–14, 2011.

[70] Alexander S Moffett, Andrea Falcón-Cortés, and Michele Di Pierro. Quantifying the influence of genetic context on duplicated mammalian genes. Dataset on Zenodo: 10.5281/zenodo.19322675, 2026.

[71] Dieter Kraft. A software package for sequential quadratic programming. Forschungsbericht-Deutsche Forschungs- und Versuchsanstalt fur Luft- und Raumfahrt, 1988.

[72] Pauli Virtanen, Ralf Gommers, Travis E. Oliphant, Matt Haberland, Tyler Reddy, David Cournapeau, Evgeni Burovski, Pearu Peterson, Warren Weckesser, Jonathan Bright, Stéfan J. van der Walt, Matthew Brett, Joshua Wilson, K. Jarrod Millman, Nikolay Mayorov, Andrew R. J. Nelson, Eric Jones, Robert Kern, Eric Larson, C J Carey, İlhan Polat, Yu Feng, Eric W. Moore, Jake VanderPlas, Denis Laxalde, Josef Perktold, Robert Cimrman, Ian Henriksen, E. A. Quintero, Charles R. Harris, Anne M. Archibald, Antônio H. Ribeiro, Fabian Pedregosa, Paul van Mulbregt, and SciPy 1.0 Contributors. SciPy 1.0: Fundamental Algorithms for Scientific Computing in Python. Nature Methods, 17:261–272, 2020.

[73] Fabian Sievers, Andreas Wilm, David Dineen, Toby J Gibson, Kevin Karplus, Weizhong Li, Rodrigo Lopez, Hamish McWilliam, Michael Remmert, Johannes Söding, et al. Fast, scalable generation of high-quality protein multiple sequence alignments using Clustal Omega. Molecular Systems Biology, 7(1):539, 2011.

[74] Sean Upchurch, Emilio Palumbo, Jeremy Adams, David Bujold, Guillaume Bourque, Jared Nedzel, Keenan Graham, Meenakshi S Kagda, Pedro Assis, Benjamin Hitz, et al. RNAget: an API to securely retrieve RNA quantifications. Bioinformatics, 39(4):btad126, 2023.

