## Supplemental Information for "Detecting constraints on mammalian gene order with a neutral model of genome evolution"

[⋆]Email: a.moffett@northeastern.edu

[†]Email: m.dipierro@northeastern.edu


#### 1 Methods

##### 1.1 Definitions and preliminaries

###### 1.1.1 Species tree

We assume that we have a species tree with nodes $\mathcal{V}$ and branches $\mathcal{E}$. The leaves of this species tree correspond to the species in our analysis, and we define the set of branches along the shortest path between any two species $A$ and $B$ as $\mathcal{P}(A, B)$.

###### 1.1.2 Ancestral genome

We model the ancestral genome of any two species $A$ and $B$ as a single infinitely long graph with nodes representing genes and edges representing inter-gene regions. Each node in the ancestral genome graph has a degree of 2 and the graph is acyclic. For the sake of simplicity, we will generally refer to inter-gene regions as “sites.” To eventually find the distribution of synteny block sizes between two species $A$ and $B$, we choose an arbitrary site and assume that at least one breakpoint as occurred on this site at some point along $\mathcal{P}(A, B)$. We will call the site we have conditioned on the “conditional site.”

From the conditional site, we arbitrarily define one direction as “left” end and the other as “right”. We use the letter $k$ to index sites, with the conditional site at $k = 0$, the site immediately to the left $k = 1$ and so on, and the site immediately to the right as $k = -1$ and so on (Fig. S12a).

##### 1.1.3 2-cuts

A 2-cut is simply a breakpoint occurring simultaneously at two distinct sites [1]. We arbitrarily call the left-hand breakpoint a initial 2-cut and the corresponding right-hand breakpoint a final 2-cut. Because a 2-cut models a single structural mutation such as an inversion, initial and final 2-cuts necessarily occur in pairs, both on the same branch of the species tree.

We write the number of initial 2-cuts at the $k$-th site on branch $l$ of the phylogenetic tree as $N_{kl}$. Note that $k = 0$ denotes the conditional site. Similarly, we write the number of initial 2-cuts that occur at the $k$-th site to the left of the conditional site and that do not have a final 2-cut at the sites $k' \in \{k-1, k-2, \ldots, 0\}$ as $R_{kl}$, where by definition $R_{0l} = N_{0l}$ (Fig. S12b & c). We also write the total number of final 2-cuts, regardless of where their corresponding initial 2-cuts originate, at site $k$ as $M_{kl}$ (Fig. S12d).

The set of initial 2-cuts at $k = 0$ at each branch on the path $\mathcal{P}(A, B)$ is

$$\vec{R}^{(0)} = \{R_{0l}\}_{l \in \mathcal{P}(A,B)}. \tag{S1}$$

We define the total number of “surviving” initial 2-cuts to the left of the conditional site accumulating at $k = 0$ as

$$R_l^{(1+)} = \sum_{k=1}^{\infty} R_{kl} \tag{S2}$$

and the set of these 2-cuts over all branches on a path as

$$\vec{R}^{(1+)} = \{R_l^{(1+)}\}_{l \in \mathcal{P}(A,B)}. \tag{S3}$$

Similarly, we define

$$R_l^{(0+)} = \sum_{k=0}^{\infty} R_{kl} \tag{S4}$$

and

$$\vec{R}^{(0+)} = \{R_l^{(0+)}\}_{l \in \mathcal{P}(A,B)}. \tag{S5}$$

We also need to define the set of the number of final 2-cuts at $k = 0$ on a path

$$\vec{M}^{(0)} = \{M_{0l}\}_{l \in \mathcal{P}(A,B)}. \tag{S6}$$

We do not explicitly denote the path when writing the joint probabilities of the numbers of initial or final 2-cuts, but this should be clear from context. The sum notation $\sum_{\vec{R}^{(1+)}}$ is shorthand for summing over all possible values of each variable $R_l^{(1+)}$ for $l \in \mathcal{P}(A, B)$

$$\sum_{\vec{R}_l^{(1+)}} f(\vec{R}_l^{(1+)}) = \sum_{R_{l_0}^{(1+)}=0}^{\infty} \cdots \sum_{R_{l_{|\mathcal{P}(A,B)|}}^{(1+)}=0}^{\infty} f(\vec{R}^{(1+)}) \tag{S7}$$

where $f(\vec{R}^{(1+)})$ is an arbitrary function of $\vec{R}^{(1+)}$. This sum notation also applies to $\vec{R}^{(0)}$ and $\vec{M}^{(0)}$.

#### 1.2 Derivation of the synteny block size distribution

##### 1.2.1 Overview

Our goal here is to calculate the distribution of synteny block sizes for the 2-cut model with branch-dependent parameters between any two species $A$ and $B$. In order to do this, we make use of the 2-cut counts $N_{kl}$, $R_{kl}$, and $M_{kl}$ as defined above. It is convenient to calculate the distribution of synteny block sizes assuming a specific configuration of these 2-cuts have occurred on the species tree path between $A$ and $B$, and then average over all possible 2-cut configurations of the stated types. We carry out this calculation below.

##### 1.2.2 2-cut number and size distributions

The number of initial 2-cuts at site $k$ on branch $l$ is Poisson distributed with parameter $\gamma_l t_l$

$$P_l^I(N_{kl}) = \frac{e^{-\gamma_l t_l}(\gamma_l t_l)^{N_{kl}}}{N_{kl}!} \tag{S8}$$

where $\gamma_l$ is the 2-cut rate on branch $l$ sites/sub and $t_l$ is the length of branch $l$ in subs/site. The total number of final 2-cuts at site $k$ and branch $l$, ignoring the location of the corresponding initial 2-cuts, is identical

$$P_l^F(M_{kl}) = \frac{e^{-\gamma_l t_l}(\gamma_l t_l)^{M_{kl}}}{M_{kl}!} \tag{S9}$$

thanks to the fact that our labels of initial and final 2-cuts are arbitrary. We will later need the distribution over $\vec{M}^{(0)}$, which is simply

$$P^F(\vec{M}^{(0)}) = \prod_{l \in \mathcal{P}(A,B)} P_l^F(M_{0l}). \tag{S10}$$

Conditioned on an initial 2-cut on branch $l$, a final 2-cut will occur at an adjacent site with probability

$$q_l^{F|I} = 1 - e^{-\theta_l} \tag{S11}$$

where $\theta_l$ is a parameter determining the mean size of 2-cuts on branch $l$. This determines the distribution of 2-cut sizes on branch $l$

$$p_l(n) = e^{-\theta_l(n-1)}(1 - e^{-\theta_l}) \tag{S12}$$

where $n$ is the number of genes encompassed by a 2-cut.

The distribution over $R_l^{(0)}$ is identical to Eqs. S8 & S9 and we can find the joint distribution of $\vec{R}^{(0)}$ according to

$$P_0(\vec{R}^{(0)}) = \prod_{l \in \mathcal{P}(A,B)} \frac{e^{-\gamma_l t_l}(\gamma_l t_l)^{R_{0l}}}{R_{0l}!} \tag{S13}$$

while the distributions over $R_l^{(0+)}$ and $R_l^{(1+)}$ can be found as follows. Conditioned on the number of initial 2-cuts at site $k$ on branch $l$, $N_{kl}$, the number of those 2-cuts with a final 2-cut at any site with a negative index follows a binomial distribution

$$P(R_{kl}|N_{kl}) = \binom{N_{kl}}{R_{kl}} e^{-\theta_l k R_{kl}}(1 - e^{-\theta_l k})^{N_{kl} - R_{kl}}. \tag{S14}$$

To reiterate, this is because the probability that an initial 2-cut occurs at site $k$ and has not had a final 2-cut by $k = 0$ is equal to $\left(1 - q_l^{F|I}\right)^k = e^{-\theta_l k}$. We want to marginalize over $N_{kl}$, which yields

$$P(R_{kl}) = \sum_{N_{kl}=0}^{\infty} P(R_{kl}|N_{kl}) P_l^I(N_{kl}) \tag{S15}$$

$$= \sum_{N_{kl}=R_{kl}}^{\infty} \binom{N_{kl}}{R_{kl}} e^{-\theta_l k R_{kl}}(1 - e^{-\theta_l k})^{N_{kl} - R_{kl}} \frac{e^{-\gamma_l t_l}(\gamma_l t_l)^{N_{kl}}}{N_{kl}!} \tag{S16}$$

$$= \frac{(\gamma_l t_l e^{-\theta_l k})^{R_{kl}}}{R_{kl}!} \sum_{N_{kl}=R_{kl}}^{\infty} \frac{e^{-\gamma_l t_l}(\gamma_l t_l)^{N_{kl} - R_{kl}}}{(N_{kl} - R_{kl})!}(1 - e^{-\theta_l k})^{N_{kl} - R_{kl}} \tag{S17}$$

$$= \frac{e^{-\gamma_l t_l e^{-\theta_l k}}(\gamma_l t_l e^{-\theta_l k})^{R_{kl}}}{R_{kl}!} \tag{S18}$$

which is another Poisson distribution with parameter $\gamma_l t_l e^{-\theta_l k}$, where we have recognized the infinite sum in Eq. S17 as the probability generating function of $P_l^I(N_{kl})$. Since $R_l^{(0+)}$ and $R_l^{(1+)}$ are both sums of Poisson distributed random variables, their distributions are also Poisson distributions with parameters equal to the appropriate sum of the parameters for $P(R_{kl})$

$$P(R_l^{(0+)}) = \frac{e^{-\gamma_l t_l \sum_{k=0}^{\infty} e^{-\theta_l k}}(\gamma_l t_l \sum_{k=0}^{\infty} e^{-\theta_l k})^{R_l^{(0+)}}}{R_l^{(0+)}!} \tag{S19}$$

$$= \frac{e^{-\frac{\gamma_l t_l}{1 - e^{-\theta_l}}} \left(\frac{\gamma_l t_l}{1 - e^{-\theta_l}}\right)^{R_l^{(0+)}}}{R_l^{(0+)}!} \tag{S20}$$

and

$$P(R_l^{(1+)}) = \frac{e^{-\gamma_l t_l \sum_{k=1}^{\infty} e^{-\theta_l k}} (\gamma_l t_l \sum_{k=1}^{\infty} e^{-\theta_l k})^{R_l^{(1+)}}}{R_l^{(1+)}!} \tag{S21}$$

$$= \frac{e^{-\frac{\gamma_l t_l e^{-\theta_l}}{1-e^{-\theta_l}}} \left(\frac{\gamma_l t_l e^{-\theta_l}}{1-e^{-\theta_l}}\right)^{R_l^{(1+)}}}{R_l^{(1+)}!}. \tag{S22}$$

Since the 2-cuts on different branches are independent of one another, we can separately take the products of Eqs. S19 & S21 over branches in a path to find

$$P_{0+}(\vec{R}^{(0+)}) = \prod_{l \in \mathcal{P}(A,B)} P(R_l^{(0+)}) \tag{S23}$$

and

$$P_{1+}(\vec{R}^{(1+)}) = \prod_{l \in \mathcal{P}(A,B)} P(R_l^{(1+)}). \tag{S24}$$

##### 1.2.3 Conditional synteny block size distributions

Conditioning on $\vec{R}^{(0+)}$, the probability that no 2-cut of either type occurs on branch $l$ at some site with negative index is equal to

$$Q_l^{(0+)} = \prod_{k=0}^{\infty} \left(1 - q_l^{F|I}\right)^{R_{kl}} q_l^I(0) \tag{S25}$$

$$= e^{-\gamma_l t_l} e^{-\theta_l R_l^{(0+)}}. \tag{S26}$$

The probability of no such 2-cut occurring on a path is simply

$$Q^{(0+)} = \prod_{l \in \mathcal{P}(A,B)} Q_l^{(0+)}. \tag{S27}$$

Using Eq. S27 in a geometric distribution, the conditional probability that we end up with a synteny block with $n$ genes between the conditional site and another 2-cut is

$$P_{AB}(n|\vec{R}^{(0+)}; \vec{x}) = \left(Q^{(0+)}\right)^{(n-1)} \left(1 - Q^{(0+)}\right) \tag{S28}$$

$$= \prod_{l \in \mathcal{P}(A,B)} e^{-\left(\gamma_l t_l + \theta_l R_l^{(0+)}\right)(n-1)} \left(1 - \prod_{l \in \mathcal{P}(A,B)} e^{-\gamma_l t_l + \theta_l R_l^{(0+)}}\right)$$

where we emphasize the dependence on the pair of species $A$ and $B$ and the parameters $\vec{x}$. The derivation of $P_{AB}(n|\vec{R}^{(1+)}; \vec{x})$ is identical, except that the product in Eq. S25 starts at $k = 1$.

##### 1.2.4 The synteny block size distribution

We are now prepared to write down an expression for the synteny block size distribution between species $A$ and $B$. Essentially, we need to marginalize over $\vec{R}^{(0+)}$ in Eq. S28 while accounting for the fact we have assumed that at least one 2-cut (either initial or final) has occurred at the conditional site. This amounts to

$$P_{AB}(n;\vec{x}) = \frac{\sum_{\vec{R}^{(0+)}} P_{0+}(\vec{R}^{(0+)})P(n|\vec{R}^{(0+)};\vec{x}) - P^F(\vec{0})P_0(\vec{0})\sum_{\vec{R}^{(1+)}} P_{1+}(\vec{R}^{(1+)})P(n|\vec{R}^{(1+)};\vec{x})}{1 - P^F(\vec{0})P_0(\vec{0})} \tag{S29}$$

where we have subtracted out all 2-cut configurations where there are zero 2-cuts at $k = 0$. We calculate the first sum in Eq. S29 as follows

$$\begin{align}
\sum_{\vec{R}^{(0+)}} P_{0+}(\vec{R}^{(0+)})P_{AB}(n|\vec{R}^{(0+)};\vec{x}) =& \sum_{\vec{R}^{(0+)}} P_{0+}(\vec{R}^{(0+)})\Bigg(\prod_{l\in\mathcal{P}(A,B)} e^{-\left(\gamma_l t_l+\theta_l R_l^{(0+)}\right)(n-1)} \tag{S30}\\
&- \prod_{l\in\mathcal{P}(A,B)} e^{-\left(\gamma_l t_l+\theta_l R_l^{(0+)}\right)n}\Bigg) \\
=& e^{-\Gamma_{AB}(n-1)} \prod_{l\in\mathcal{P}(A,B)} \sum_{R_l^{(0+)}=0}^{\infty} P(R_l^{(0+)})e^{-\theta_l R_l^{(0+)}(n-1)} \tag{S31}\\
&- e^{-\Gamma_{AB}n} \prod_{l\in\mathcal{P}(A,B)} \sum_{R_l^{(0+)}=0}^{\infty} P(R_l)e^{-\theta_l R_l^{(0+)}n} \\
=& e^{-\Gamma_{AB}(n-1)} \exp\left(-\sum_{l\in\mathcal{P}(A,B)} \frac{\gamma_l t_l}{1-e^{-\theta_l}}\left(1-e^{-\theta_l(n-1)}\right)\right) \tag{S32}\\
&- e^{-\Gamma_{AB}n} \exp\left(-\sum_{l\in\mathcal{P}(A,B)} \frac{\gamma_l t_l}{1-e^{-\theta_l}}\left(1-e^{-\theta_l n}\right)\right)
\end{align}$$

where we have made use of the Poisson moment generating function in Eq. S32. We can calculate the second sum in Eq. S29 in an analogous manner according to

$$\begin{align}
\sum_{\vec{R}^{(1+)}} P_{1+}(\vec{R}^{(1+)})P_{AB}(n|\vec{R}^{(1+)};\vec{x}) =& \sum_{\vec{R}^{(1+)}} P_{1+}(\vec{R}^{(1+)})\Bigg(\prod_{l\in\mathcal{P}(A,B)} e^{-\left(\gamma_l t_l+\theta_l R_l^{(1+)}\right)(n-1)} \tag{S33}\\
&- \prod_{l\in\mathcal{P}(A,B)} e^{-\left(\gamma_l t_l+\theta_l R_l^{(1+)}\right)n}\Bigg) \\
=& e^{-\Gamma_{AB}(n-1)} \prod_{l\in\mathcal{P}(A,B)} \sum_{R_l^{(1+)}=0}^{\infty} P(R_l^{(1+)})e^{-\theta_l R_l^{(1+)}(n-1)} \tag{S34}\\
&- e^{-\Gamma_{AB}n} \prod_{l\in\mathcal{P}(A,B)} \sum_{R_l^{(1+)}=0}^{\infty} P(R_l^{(1+)})e^{-\theta_l R_l^{(1+)}n} \\
=& e^{-\Gamma_{AB}(n-1)} \exp\left(-\sum_{l\in\mathcal{P}(A,B)} \frac{\gamma_l t_l e^{-\theta_l}}{1-e^{-\theta_l}}\left(1-e^{-\theta_l(n-1)}\right)\right) \tag{S35}\\
&- e^{-\Gamma_{AB}n} \exp\left(-\sum_{l\in\mathcal{P}(A,B)} \frac{\gamma_l t_l e^{-\theta_l}}{1-e^{-\theta_l}}\left(1-e^{-\theta_l n}\right)\right)
\end{align}$$

To simplify our notation, we define the following quantities

$$\Gamma_{AB} = \sum_{l \in \mathcal{P}(A,B)} \gamma_l t_l \tag{S36}$$

$$\Omega_{AB}[n] = \sum_{l \in \mathcal{P}(A,B)} \frac{\gamma_l t_l}{1 - e^{-\theta_l}} \left(1 - e^{-\theta_l n}\right) \tag{S37}$$

$$\Lambda_{AB}[n] = \sum_{l \in \mathcal{P}(A,B)} \frac{\gamma_l t_l e^{-\theta_l}}{1 - e^{-\theta_l}} \left(1 - e^{-\theta_l n}\right). \tag{S38}$$

where $\Omega_{AB}[n]$ and $\Lambda_{AB}[n]$ are functions of the synteny block size $n$. Finally, we can plug Eqs. S10, S13, S32 & S35 into Eq. S29 to find an expression for the synteny block size distribution between species $A$ and $B$

$$\begin{aligned} P_{AB}(n; \vec{x}) = \frac{e^{-\Gamma_{AB} n}}{1 - e^{-2\Gamma_{AB}}} \bigg( & e^{-(\Omega_{AB}[n-1] - \Gamma_{AB})} - e^{-\Omega_{AB}[n]} \\ & - e^{-(\Lambda_{AB}[n-1] + \Gamma_{AB})} + e^{-(\Lambda_{AB}[n] + 2\Gamma_{AB})} \bigg) \end{aligned} \tag{S39}$$

This distribution is defined over $n \in \{1, 2, 3, \dots\}$. Because we consider a minimum synteny block size of $n_{min} = 3$, we need to ensure proper normalization, giving us our final result

$$\begin{aligned} P_{AB}(n; \vec{x}) = \frac{e^{-\Gamma_{AB} n}}{Z(1 - e^{-2\Gamma_{AB}})} \bigg( & e^{-(\Omega_{AB}[n-1] - \Gamma_{AB})} - e^{-\Omega_{AB}[n]} \\ & - e^{-(\Lambda_{AB}[n-1] + \Gamma_{AB})} + e^{-(\Lambda_{AB}[n] + 2\Gamma_{AB})} \bigg) \end{aligned} \tag{S40}$$

with $n \in \{n_{\min}, n_{\min} + 1, n_{\min} + 2, \dots\}$ and normalization constant

$$\begin{aligned} Z = 1 - \sum_{n=1}^{n_{\min}-1} \frac{e^{-\Gamma_{AB} n}}{1 - e^{-2\Gamma_{AB}}} \bigg( & e^{-(\Omega_{AB}[n-1] - \Gamma_{AB})} - e^{-\Omega_{AB}[n]} \\ & - e^{-(\Lambda_{AB}[n-1] + \Gamma_{AB})} + e^{-(\Lambda_{AB}[n] + 2\Gamma_{AB})} \bigg). \end{aligned} \tag{S41}$$

#### 1.3 Derivation of the gene block survival probability

##### 1.3.1 Overview

Here, we are interested in the probability that some block of $n$ genes appearing sequentially in an ancestral genome will survive in the same order along each branch $l$ of the species tree. We primarily use the synteny block size distribution in Eq. S40 to fit the model parameters, while gene block survival probabilities are directly used to test for evolutionary constraint on a block of genes.

##### 1.3.2 Gene block survival probability

On one branch $l$ of the species tree the probability that there are no initial 2-cuts in the $n-1$ inter-gene regions of a block of $n$ genes is just $e^{-\gamma_l t_l (n-1)}$. We must also have no final 2-cuts occur in the same sites. We can account for $N_{kl}$ initial cuts on branch $l$ occurring at the $k$th site adjacent to our focal $n$ genes (Fig. SS13), where each of these initial cuts have a final cut outside of the $n-1$ sites in the focal gene block. To start, if there is an initial cut at the $k$th intergene region outside the $n$ gene block, the probability that the final cut will not fall within the $n-1$ sites is

$$q_{kl}^{B}(n) = 1 - \sum_{z=k}^{k+n-2} e^{-\theta_l(z-1)}(1 - e^{-\theta_l}) \tag{S42}$$

$$= 1 - e^{-\theta_l(k-1)} + e^{-\theta_l(k+n-2)} \tag{S43}$$

There can be any number of these initial cuts at the $k$th intergene region, all of which must not have corresponding final cuts within the $n-1$ focal intergene regions. Accounting for the probability of any number of initial cuts, we have the probability that no initial cuts at $k$ have a final cut within the intergene regions between the focal $n$ genes

$$Q_{kl}^{B}(n) = \sum_{N_{kl}=0}^{\infty} \frac{(\gamma_l t_l)^{N_{kl}} e^{-\gamma_l t_l}}{N_{kl}!} \left[1 - e^{-\theta_l(k-1)} + e^{-\theta_l(k+n-2)}\right]^{N_{kl}}. \tag{S44}$$

Recognizing this as the probability generating function of a Poisson distribution with parameter $\gamma_l t_l$ evaluated at $1 - e^{-\theta_l(k-1)} + e^{-\theta_l(k+n-2)}$, we can rewrite this as

$$Q_{kl}^{B}(n) = \exp\left[-\gamma_l t_l \left(e^{-\theta_l(k-1)} - e^{-\theta_l(k+n-2)}\right)\right] \tag{S45}$$

Accounting for all sites where an initial cut could occur outside the $n-1$ intergene regions, together with the initial cuts that could occur within the $n-1$ intergene regions, we have the overall probability of the $n$ gene sequence retaining its order

$$s_l(n) = e^{-\gamma_l t_l(n-1)} \prod_{k=1}^{\infty} \exp\left[-\gamma_l t_l \left(e^{-\theta_l(k-1)} - e^{-\theta_l(k+n-2)}\right)\right] \tag{S46}$$

$$= \exp\left[-\gamma_l t_l \left(n + \frac{e^{-\theta_l} - e^{-\theta_l(n-1)}}{1 - e^{-\theta_l}}\right)\right] \tag{S47}$$

In this model, the probability of a gene block remaining through a certain period of evolutionary time is only due to the relative positioning of the constituent genes in the genome. In this sense, our model is a neutral model of gene order evolution. We also discount the possibility of a gene block splitting and reconstituting through a fusion in an evolutionary trajectory. We assume that this type of gene order homoplaisy is highly unlikely and can be safely ignored.

#### 1.4 Conservation time distributions

The set of all possible conservation times is

$$\mathcal{T} = \left\{\sum_{l \in O_R} t_l \ \forall H \in \mathcal{H}\right\} \tag{S48}$$

where $O_R$ is the set of branches where a gene block is retained for history $H$. Instead of directly finding the distribution over $\mathcal{T}$, it is convenient to discretize the conservation time, assigning each conservation time to the closest value in the set

$$\mathcal{D} = \{\delta t, 2\delta t, 3\delta t, \ldots, B\delta t\} \tag{S49}$$

where $B$ is the number of bins, $\delta t > 0$ is the bin size, and

$$B\delta t \geq \sum_{l \in \mathcal{E}} t_l. \tag{S50}$$

From this point on, we assume that all times are discretized and assigned to the closest time in $\mathcal{D}$. Abusing notation, we write $t_{(m,c)}$ to be the length of the branch between node $m$ and one of its child nodes $c$ (everywhere else we have written $t_l$ where $l$ is the branch *index*). We define the function

$$R_{(m,c)}(T) = \begin{cases} s_{(m,c)}(n)P_c(T - t_{(m,c)}) & c \text{ is not a leaf and } T > 0 \\ s_{(m,c)}(n) & c \text{ is a leaf and } T = t_{(m,c)} \\ 1 - s_{(m,c)}(n) & T = 0 \\ 0 & \text{otherwise} \end{cases} \tag{S51}$$

which we can then use to recursively define the distribution over $T$ for a subtree rooted at node $m$

$$P_m(T) = R_{(m,c_1)}(T) \star R_{(m,c_2)}(T) \tag{S52}$$

where $c_1$ and $c_2$ are the two child nodes of $m$ and $\star$ is the discrete convolution operator. For the sake of simplicity, we suppress dependence on $n$ in our notation. The distribution over $T$ is equal to Eq. S52 at the tree root

$$P(T) = P_{\text{Root}}(T). \tag{S53}$$

This distribution is approximate, and we demonstrate convergence of $P(T)$ with decreasing $\delta t$ (Fig. S13). We also show a close match between Eq. S53 and simulations (Fig. S2).

If we condition on a gene block being present in any number of species (i.e. leaves), then we modify Eq. S51 so that $s_{(m,c)}(n)$ is set to 1 for all edges along the path between each of the specified species and the root. We can also condition on a gene block being absent from any number of species by setting $s_{m,c}(n)$ to 0 when $c$ is any of the species being conditioned on. We denote presence and absence of a gene block in genomes on the dataset with a binary vector

$$\vec{a}_b \in \{0, 1\}^{|\mathcal{S}|} \tag{S54}$$

where 0 indicates that block $b$ is not present in a genome and 1 indicates the block is present. We write the distribution over $T$ conditioned on $\vec{a}_b$ as $P(T|\vec{a}_b)$ and we calculate the mean conservation time for a block given its presence and absence in all genomes in the dataset as

$$\hat{T}_b = \sum_{T \in \mathcal{D}} T P(T|\vec{a}_b). \tag{S55}$$

The $p$ value for any gene block $b$ with $n$ genes and a mean conservation time $\hat{T}$ can be calculated according to

$$p_b = \sum_{T \in \mathcal{D}} \mathbb{1}[T \geq \hat{T}_b] P(T). \tag{S56}$$

### References


[1] AS Moffett and M Di Pierro. Random, fragile, or correlated: Mechanisms of synteny decay in mammals. *Proceedings of the National Academy of Sciences, U.S.A.*, 123(43):e2605030123, 2026.

[2] Jaime Huerta-Cepas, François Serra, and Peer Bork. ETE 3: reconstruction, analysis, and visualization of phylogenomic data. *Molecular Biology and Evolution*, 33(6):1635–1638, 2016.

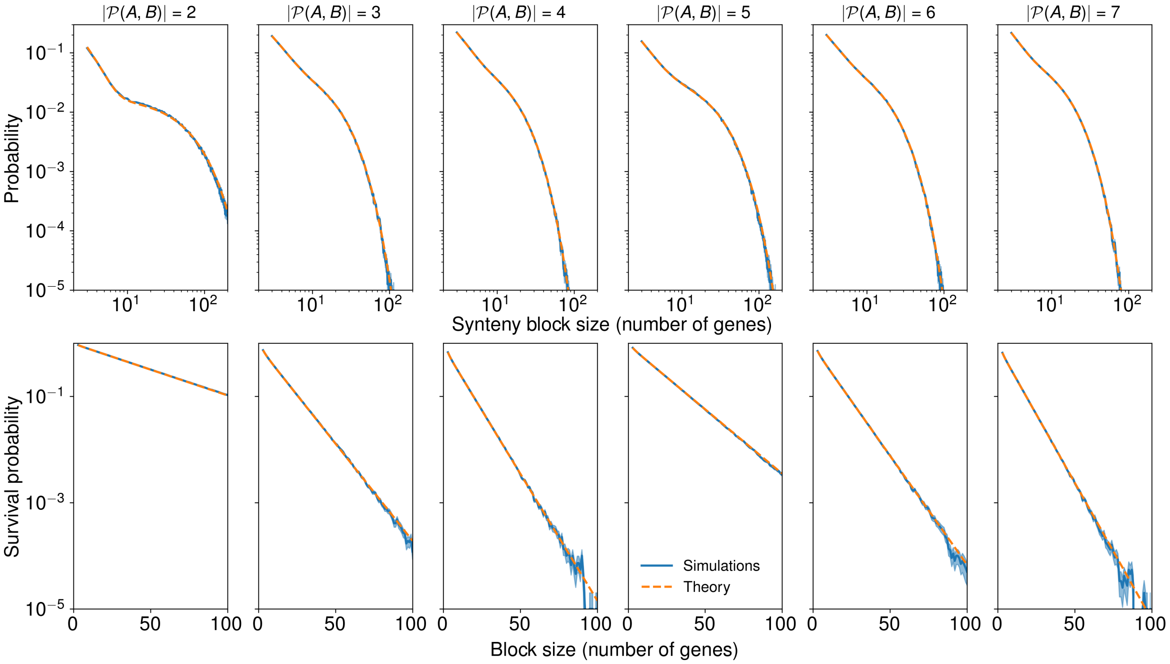


Figure S1: First row, forward simulations and theoretical synteny block size distributions are in close agreement. The dark blue line represented the mean calculated from simulations while lighter, filled-in blue regions represent standard error calculated from simulations. Each column shows a path with a different number of branches. Branch lengths and parameters were randomly generated for each column. Second row, forward simulations and theoretical gene block survival probability are also in close agreement.

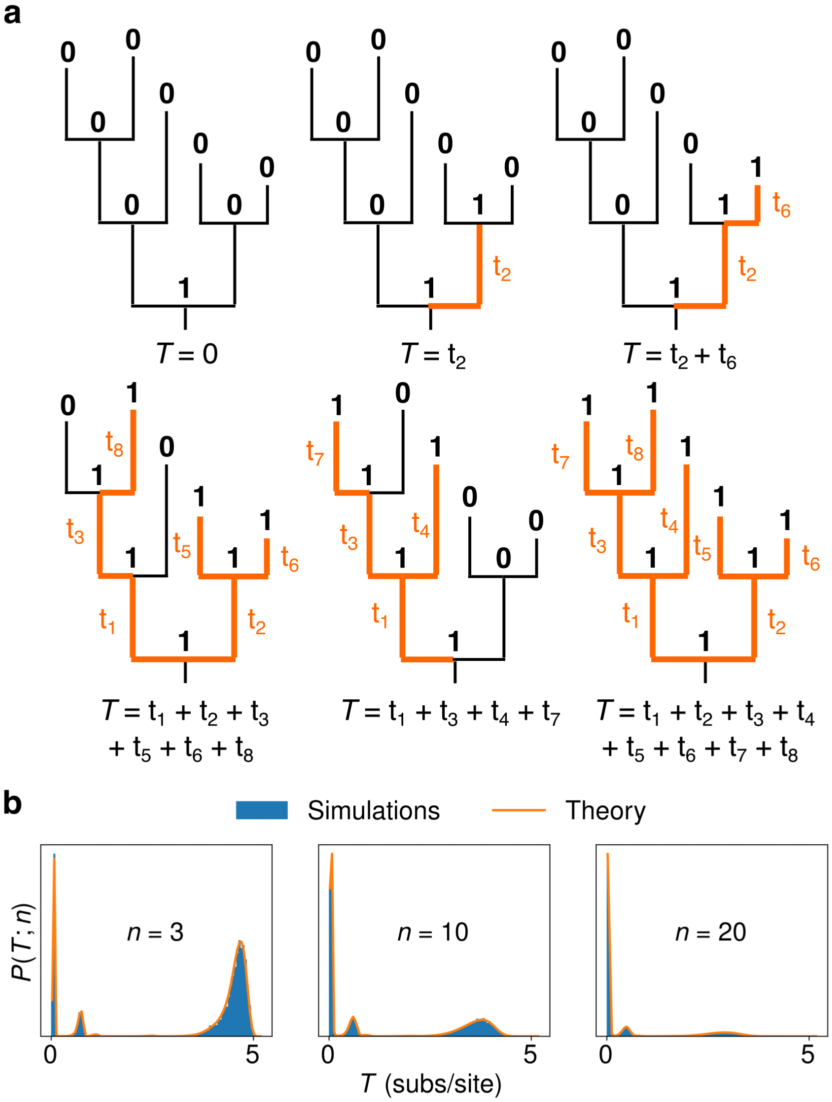


Figure S2: **a** Examples of total conservation times $T$ for a gene block present at the root of a tree. The branches over which the gene block is retained are highlighted in orange, and the corresponding branch lengths are noted next to these branches. **b** Comparison of approximate theoretical distributions of $T$ with distributions from simulations for gene block sizes $n = 3$, $n = 10$, and $n = 20$.

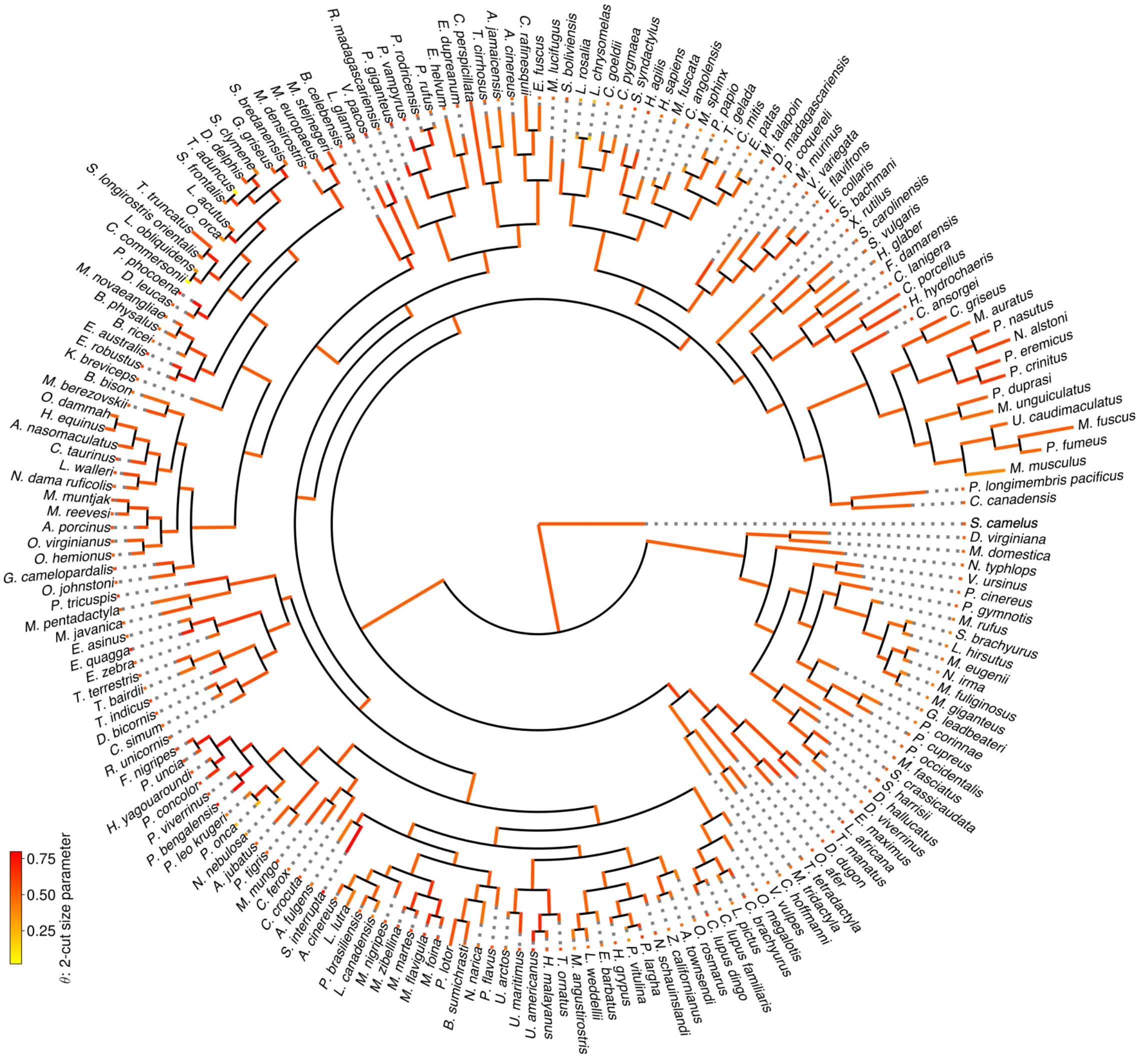


Figure S3: Inferred 2-cut size parameters ($\theta_l$) for each branch of the species tree inferred for our dataset of 193 mammalian genomes and 1 outgroup bird genome. The tree image was created using the ETE3 toolkit [2].

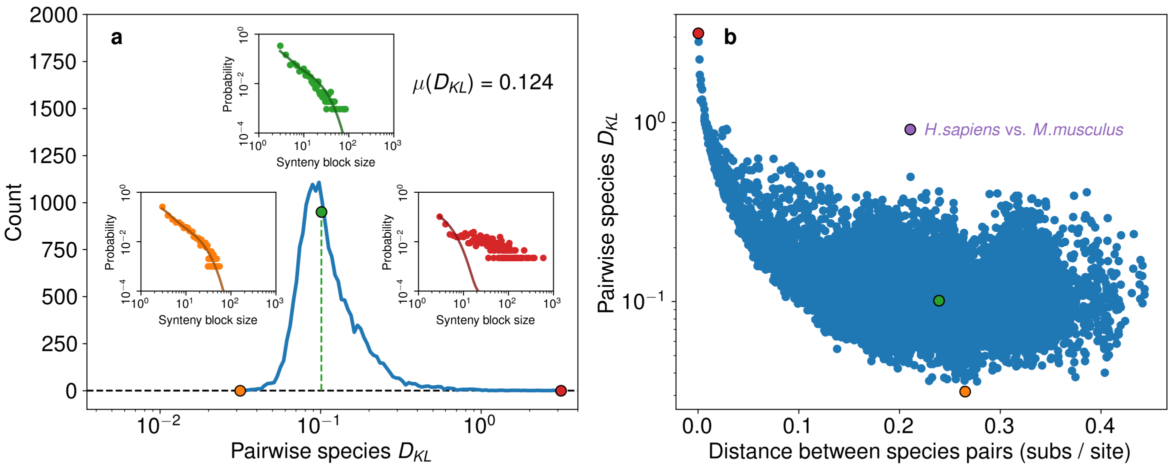


Figure S4: **a** Distribution of pairwise species Kullback-Leibler divergences for the branch-independent model. The left-most inset plot in orange shows the distribution for the species pair with the lowest Kullback-Leibler divergence, the center inset plot in green shows the same for the median species pair, and the right-most inset plot in red shows the same for the species pair with the largest Kullback-Leibler divergence. **b** As with the branch-dependent model, the neutral model fits closely related species pairs worse than more distantly related species pairs. The orange, green, and red dots correspond to the best, median, and worst species pair fits shown in **a**. The human-mouse comparison is highlighted in purple.

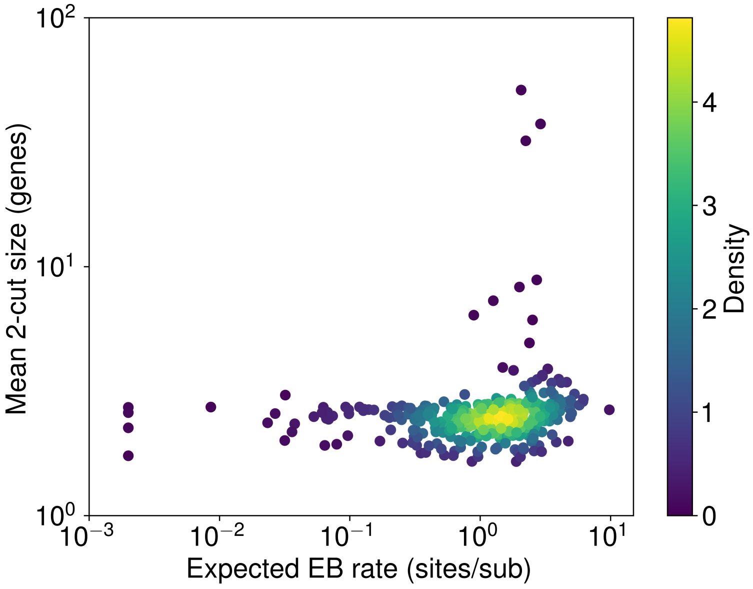


Figure S5: Joint distribution of expected evolutionary breakpoint rate (sites/sub) and mean 2-cut size over all species tree branches.

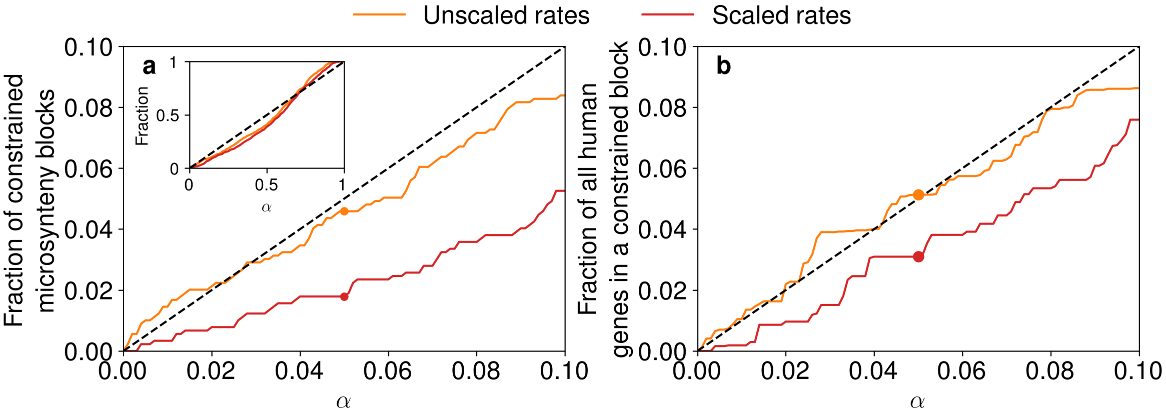


Figure S6: **a** The number of constrained human vs. possum microsynteny blocks and **b** the number of total human genes contained in constrained microsynteny blocks as a function of $\alpha$. Results for unscaled rates are shown in orange while results for scaled rates are shown in red. The dashed black line indicates equality between the specified fraction and $\alpha$. Dots indicate results for $\alpha = 0.05$.

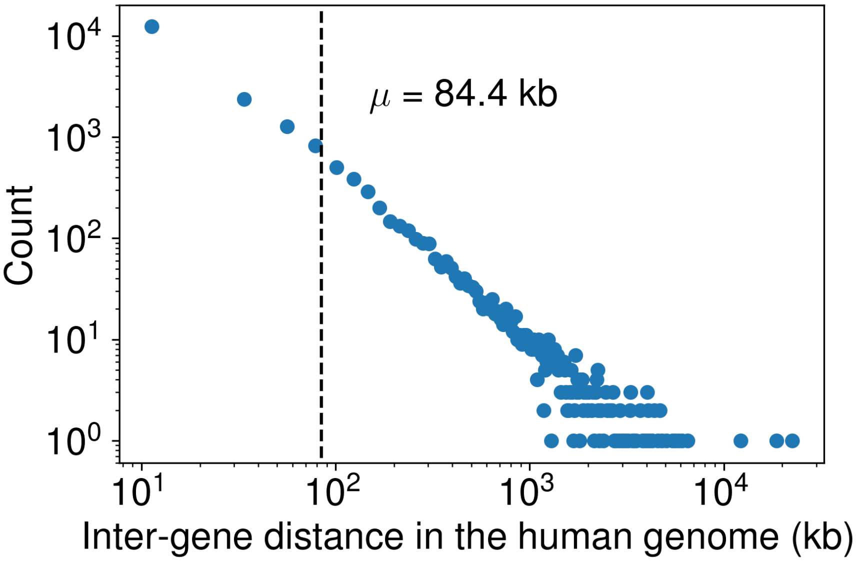


Figure S7: The distribution of inter-gene region sizes in the human genome, determined with 1,000 equally-sized bins. The mean inter-gene region size of 84.4 kb is shown with a vertical, dashed line. 19.6% of gene pairs are overlapping, and these overlapping gene pairs with inter-gene distances of 0 kb all contribute to the bin containing the smallest inter-gene distances.

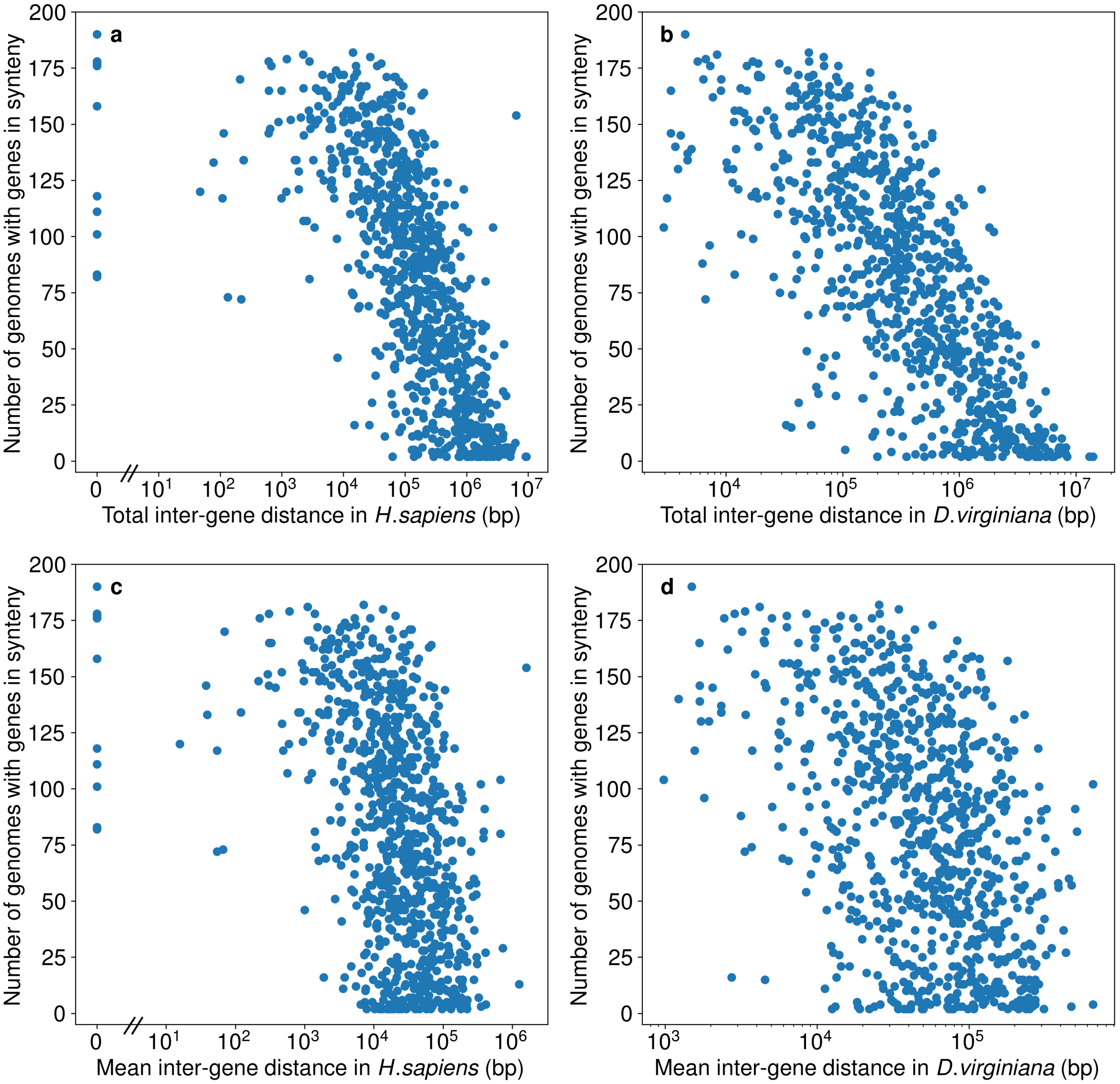


Figure S8: Inter-gene distances (in bp) within synteny blocks between *H. sapiens* and *D. virginiana* versus the number of genomes with those genes in synteny. The x-coordinate of each dot is either the total inter-gene distance for all inter-gene regions in a block or the mean inter-gene distance for that block. **a** Total inter-gene distance in *H. sapiens* versus number of genomes with genes in synteny. **b** Total inter-gene distance in *D. virginiana* versus number of genomes with genes in synteny. **c** Mean inter-gene distance in *H. sapiens* versus number of genomes with genes in synteny. **d** Mean inter-gene distance in *D. virginiana* versus number of genomes with genes in synteny.

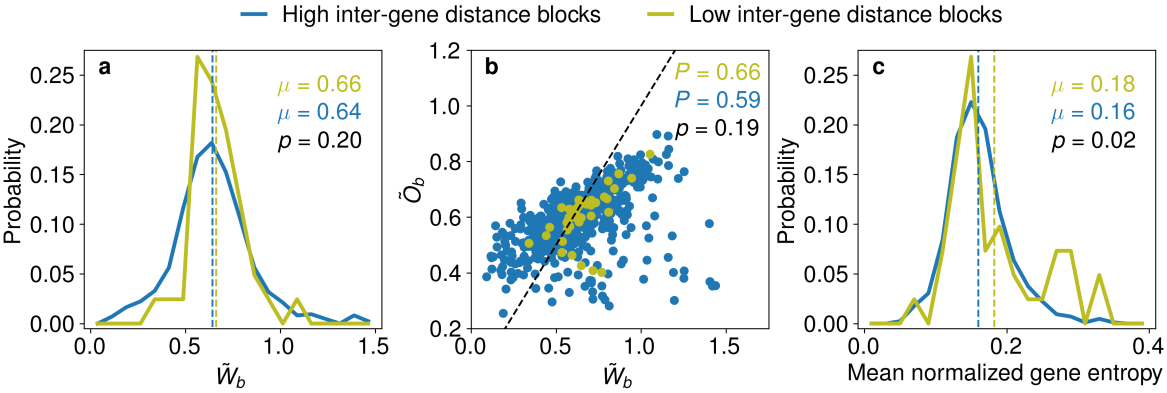


Figure S9: **a** Distributions of $\tilde{W}_b$ for the 41 human vs. possum microsynteny blocks with the shortest inter-gene distances (shown in blue) and the remaining 853 microsynteny blocks (shown in green). There is no significant difference in the means of the two distributions ($p \leq 0.05$, one-sided Welch's t-test). **b** $\tilde{W}_b$ vs. $\tilde{O}_b$ for the same two sets of microsynteny blocks as in **a**. There is no significant difference in the fraction of microsynteny blocks with $\tilde{W}_b > \tilde{O}_b$ between the two sets of microsynteny blocks ($p \leq 0.05$, one-sided Welch's t-test). **c** Distributions of the mean normalized gene entropies for the two sets of microsynteny blocks in **a** and **b**. On average, the low inter-gene distance blocks have a higher mean normalized gene entropy ($p < 0.05$, one-sided Welch's t-test).

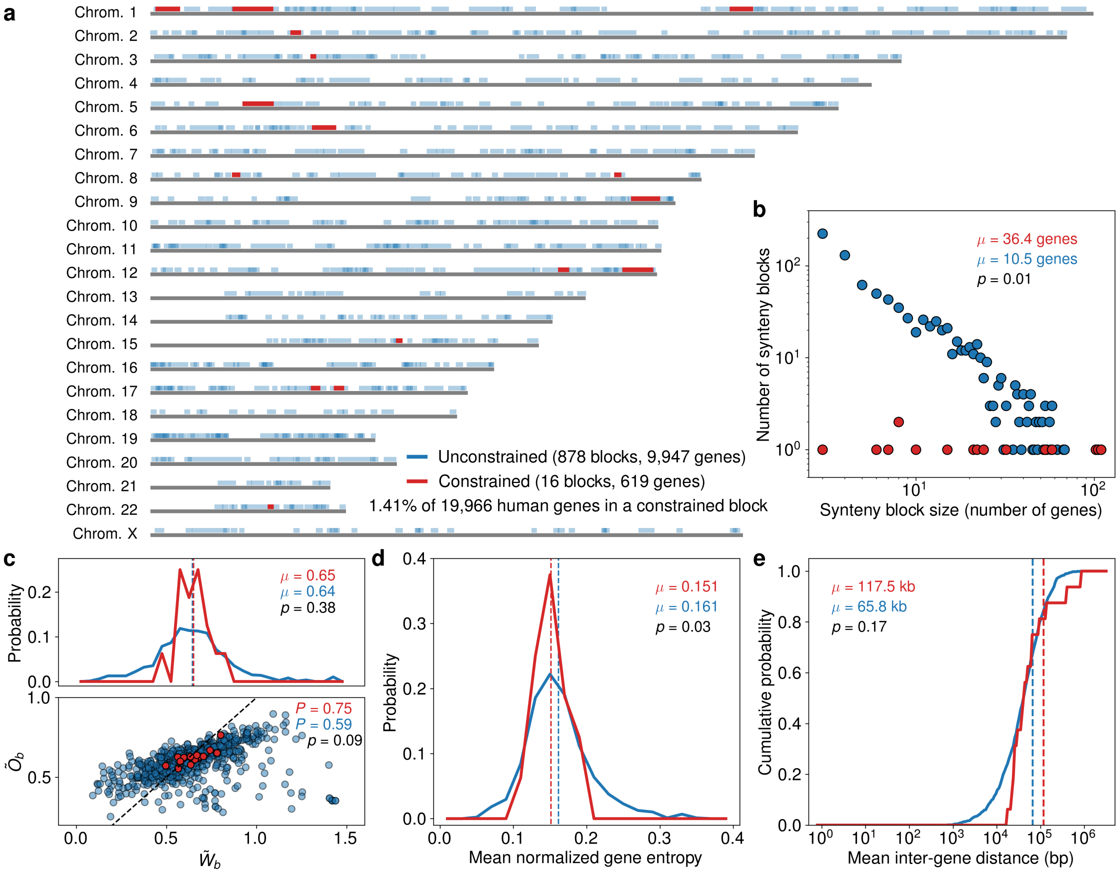



Figure S10: Results from SASQUATCH for human vs. possum microsynteny blocks when rescaling 2-cut rates by mean inter-gene distances for each synteny block. **a** Microsynteny blocks from the human vs. possum comparison, mapped onto the human genome. Unconstrained synteny blocks ($p_b > 0.05$) are shown in blue while constrained synteny blocks ($p_b \leq 0.05$) are shown in red. This color scheme applies to the entire figure. **b** Synteny block size distributions for constrained and unconstrained synteny blocks. The mean constrained synteny block size is over three times larger than that of the mean unconstrained synteny block size ($p \leq 0.05$, one-sided Welch's t-test). **c** Top, probability distributions of corrected within-block gene expression correlation factors $\tilde{W}_b$ for constrained and unconstrained synteny blocks. Constrained blocks have a slightly larger $\tilde{W}_b$ on average than unconstrained blocks, although this difference is not significant ($p > 0.05$, one-sided Welch's t-test). Bottom, scatter plots of corrected within-block gene expression correlation factors $\tilde{W}_b$ with corrected without-block gene expression correlation factors $\tilde{O}_b$ for constrained and unconstrained synteny blocks. The black dashed line indicates $\tilde{W}_b = \tilde{O}_b$. Constrained synteny blocks are more likely to have $\tilde{W}_b > \tilde{O}_b$ than unconstrained synteny blocks but the difference is not significant ($p > 0.05$, one-sided Welch's t-test). **d** Probability distributions of mean normalized gene entropies for constrained and unconstrained blocks. On average, constrained blocks have a significantly smaller mean normalized gene entropy than unconstrained blocks ($p \leq 0.05$, one-sided Welch's t-test). **e** Cumulative distribution functions of the mean inter-gene distances for constrained and unconstrained synteny blocks. Constrained synteny blocks have larger mean inter-gene distances on average than unconstrained blocks by a factor of $\sim 2$, although this difference is insignificant ($p > 0.05$, one-sided Welch's t-test).

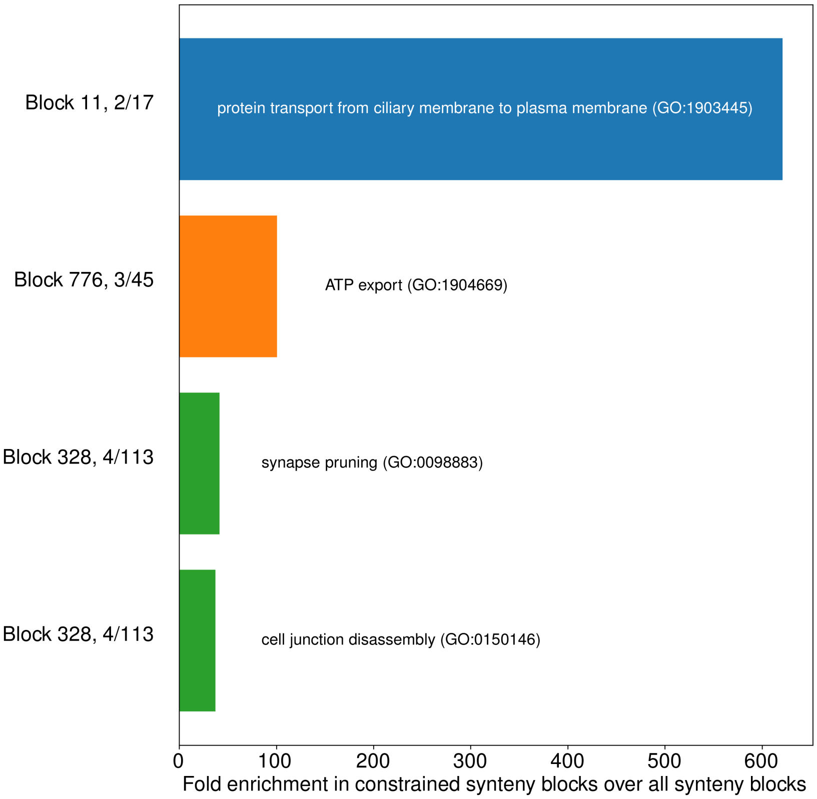


Figure S11: Results of gene ontology enrichment for constrained human vs. possum microsynteny blocks as compared with the background of all human vs. possum microsynteny blocks, using human genes in each microsynteny block. The labels on the Y-axis indicate microsynteny block index as well as the fraction of genes within the microsynteny block belonging to the corresponding gene ontology class.

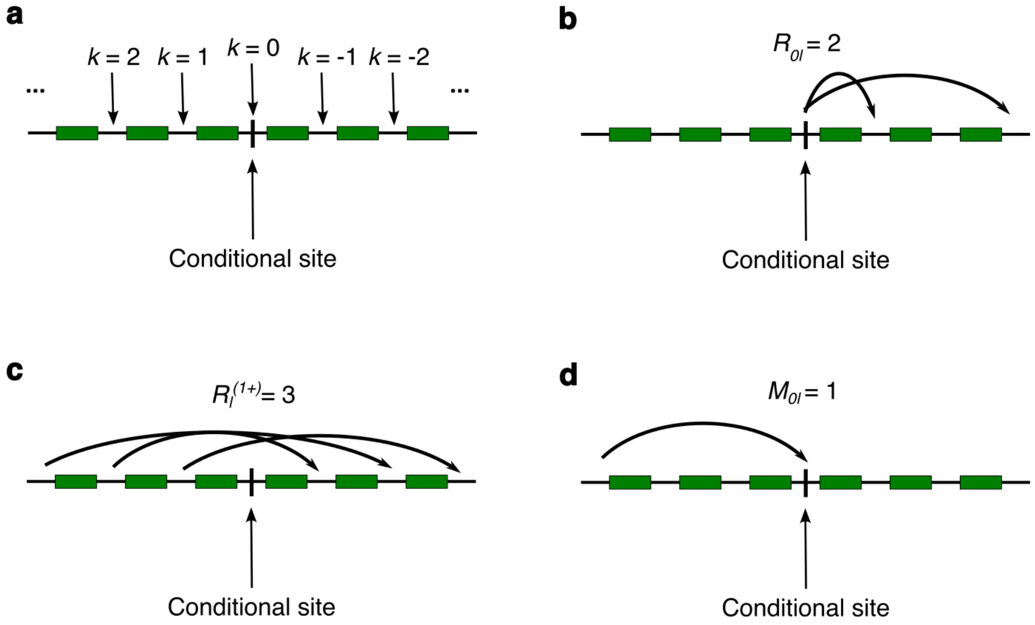


Figure S12: Definitions used in deriving the synteny block size distribution. **a** The ancestral genome, with the conditional site denoted and sites (i.e. inter-gene regions) labeled with their indices. The three dots on each side indicate that the chromosome continues on infinitely. **b** Illustration of the number of initial 2-cuts at $k = 0$ on branch $l$, $R_{kl}$, here equal to 2. **c** Illustration of the number of initial 2-cuts at sites with $k > 0$ and final 2-cuts at sites with $k < 0$ on branch $l$, $R_l^{(1+)}$, here equal to 3. Note that $R_l^{(0+)} = R_{0l} + R_l^{(1+)}$. **d** Illustration of the number of final 2-cuts at $k = 0$ on branch $l$, $M_{0l}$, here equal to 1.

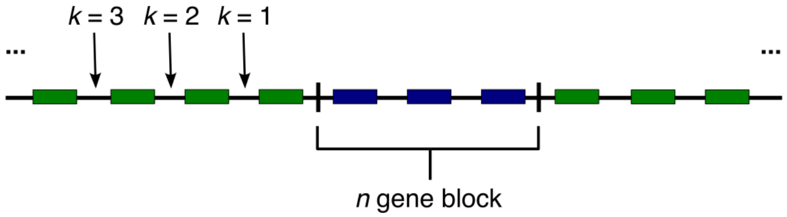


Figure S13: Problem setup for deriving the gene block survival probability. Here, we show a gene block with 3 genes and indices of sites (i.e. inter-gene regions) to the “left” of the gene block. The three dots on each side indicate that the chromosome continues on infinitely.
